# 34-color full spectrum flow cytometry panel for deep phenotyping of the tumor immune cell landscape in syngeneic cancer mouse models

**DOI:** 10.64898/2026.12.21.775771

**Authors:** Lea Skovmand Jensen, Klara Rasmussen Bollerup Lanng, Josefine Bech Jensen, Martin Roelsgaard Jakobsen, Aida Solhøj Hansen

## Abstract

Sample availability is often limited for performing deep phenotyping of immune cell infiltration in syngeneic cancer mouse models using flow cytometry. Therefore, we developed a 34-color full spectrum flow cytometry panel for in-depth characterization of the major immune cell populations, their subpopulations and level of activation and exhaustion, from a single tumor sample. The panel can identify the main subsets of T cells, including cytotoxic T cells, T helper cells, regulatory T cells, and γδ T cells, as well as natural killer/innate lymphoid cells (NK/ILCs), NKT-like cells, B cells, granulocytes, tumor-associated macrophages, monocytes, and dendritic cells. For broader characterization of the functional immune cell subsets, the panel includes markers for cellular differentiation, activation, and checkpoint inhibition. These markers have been chosen based on their relevance in tumor biology. The panel is intended for studies aimed at investigating in-depth immune phenotypic changes in different cancer models across genetic mouse strains. Flow cytometry analysis on tumor tissue can be challenging, as the high degree of autofluorescence and debris in these samples can negatively affect the resolution of the panel. Consequently, to overcome these challenges, development and optimization of the panel was performed on murine tumor tissue. The performance of the full panel was evaluated on both tumor and spleen tissue from two different mouse strains, demonstrating its broad applicability for immune phenotyping of murine tissue.

## 1 Panel presentation

### 1.1 Purpose and Appropriate Sample Types

The interplay between cancer cells, immune cells, and stromal factors in the tumor microenvironment (TME) shapes tumorigenesis. The TME is highly heterogenous and dynamic, where the composition of immune cells and their activation status can be decisive for treatment outcome and survival of cancer patients^1^. Here we present a 34-color flow cytometry panel for identification of a broad range of immune cells in the TME of preclinical syngeneic cancer mouse models (Figure 1, Tables 1 and 2). This panel serves as a valuable tool for unraveling the complexity of layers within the dynamic cellular environment of tumor tissue. It has the potential to define distinct immune cell subsets, investigate the functionality of these, as well as explain how cancer therapies modulate the immune cell landscape.

**Figure 1:**
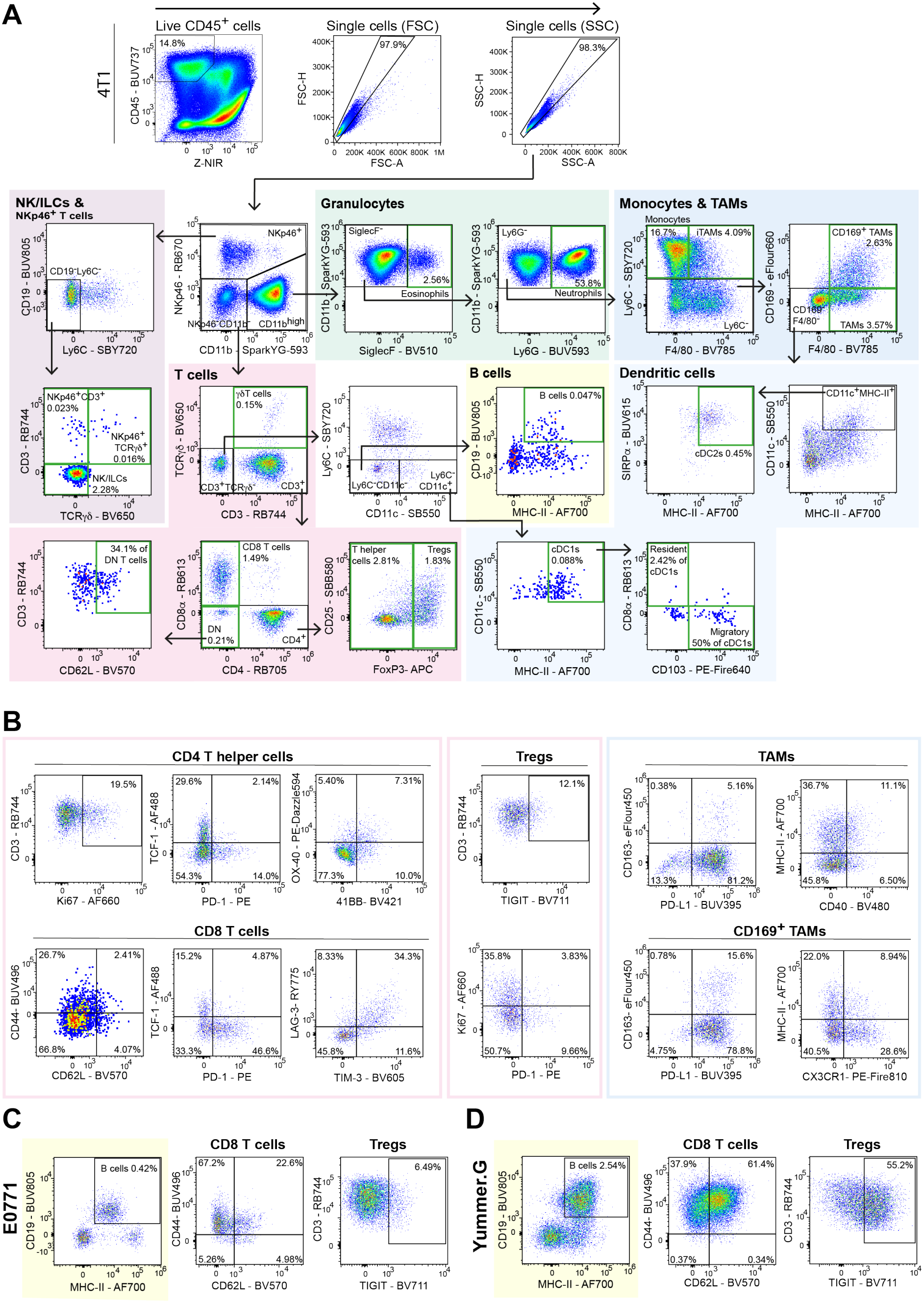
Deep immunophenotyping of tumor tissue from 4T1-tumor bearing mice. **A**, upon data cleaning using the PeacoQC algorithm, the main immune cell populations could be identified by manual gating. These include natural killer/innate lymphoid cells (NK/ILCs), NKp46^+^ T cells, B cells, eosinophils, neutrophils, monocytes and different subsets of T cells, tumor-associated macrophages (TAMs) and conventional dendritic cells (cDCs). Arrows indicate the gating sequence, and the start of the arrow indicates the population visualized in the next plot. In the top panel, gates are shown as percentages of the parent population. In all other plots, the gates indicate percentages of the single cell population defined by side scatter (SSC), unless otherwise stated on the plot. **B,** Expression of selected activation and inhibition markers on CD4 T helper cells, CD8 T cells, regulatory T cells, and two different TAM subpopulations. The numbers show the percentages of the indicated cell population. **C-D**, Selected immune cell subtypes and activation markers in the E0771 (**C**) and Yummer.G (**D**) tumor models. Populations were identified using the same gating strategy applied to 4T1 tumors and guided by FMO controls. Percentages of B cells are shown relative to the single cell population defined by side scatter. The remaining plots depict percentages relative to the indicated parent population. iTAMs = intermediate TAMs, Tregs = regulatory T cells, cDCs = conventional dendritic cells.

**Table 1:**
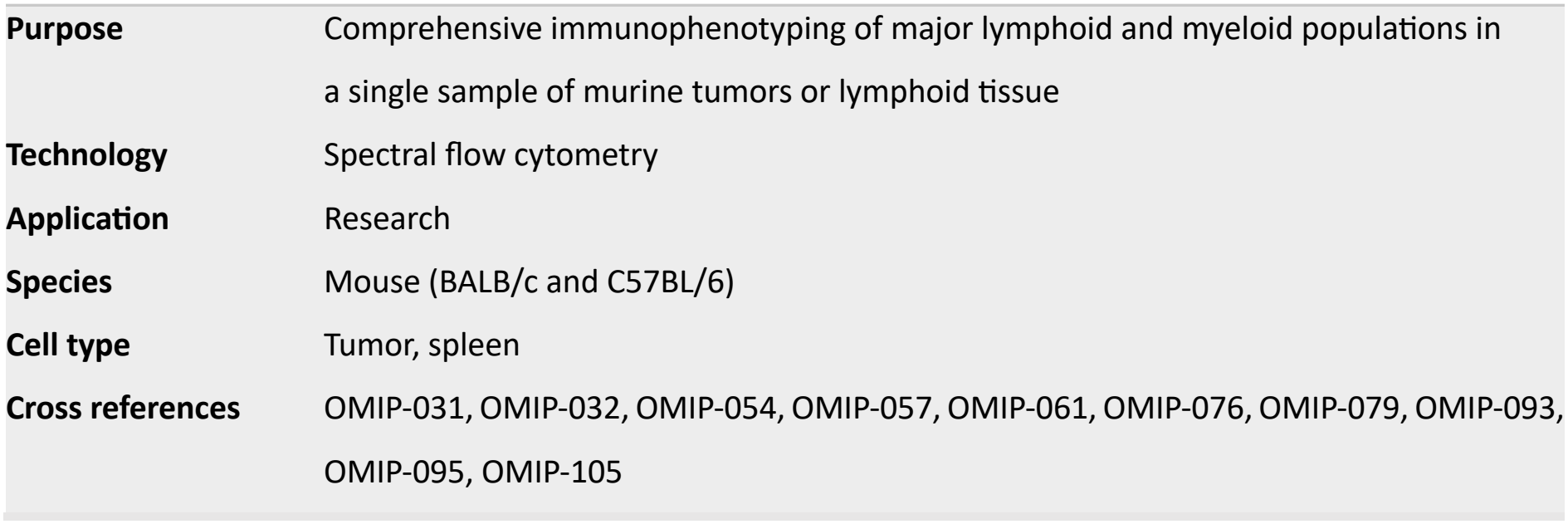
Summary table.

**Table 2:** Summary table for antibodies in the panel.

| **Specificity** | **Alternative nomenclature** | **Fluorochrome** | **Clone** | **Purpose** |
|---|---|---|---|---|
| CD274 | PD-L1 | BUV395 | MIH5 | Immune checkpoint, expressed on different immune cells and some cancer cells |
| CD44 |  | BUV496 | IM7 | Activation marker expressed on T lymphocytes and cancer stem cells |
| Ly6G |  | BUV563 | 1A8 | Neutrophils |
| CD172 | SIRPα | BUV615 | P84 | Immune checkpoint, expressed on myeloid cells, lineage marker for DC subsets |
| CD45 |  | BUV737 | 30-F11 | Leukocytes |
| CD19 |  | BUV805 | ID3 | B cells |
| CD137 | 41BB | BV421 | 1AH2 | Co-stimulatory receptor on activated CD4+ and CD8+ T cells |
| CD163 |  | eFluor450 | TNKUPJ | Phenotypic marker on immune suppressive macrophages |
| CD40 |  | BV480 | 3/23 | Co-stimulatory molecule on antigen presenting cells |
| CD170 | SiglecF | BV510 | E50-2440 | Eosinophils |
| CD62L |  | BV570 | MEL-14 | Naive and central memory T cells |
| CD366 | TIM-3 | BV605 | 5D12/TIM-3 | Immune checkpoint, expressed on T cells |
| TCRγδ |  | BV650 | GL3 | γδ T cells |
| TIGIT |  | BV711 | 1G9 | Immune checkpoint, expressed on T cells and NK cells |
| F4/80 |  | BV785 | BM8 | Macrophages, eosinophils |
| TCF-1 | TCF-7 | AF488 | S33-966 | Transcription factor for progenitor T cells |
| CD11c |  | SparkBlue-550 | N418 | Phenotypic marker on granulocytes, subset of B cells, dendritic cells, and macrophages |
| CD25 |  | SBB580 | PC61.5.3 | Tregs, activated T cells and malignant lymphocytes |
| CD8α |  | RB613 | 53-6.7 | CD8α T cells |
| CD335 | NKp46 | RB670 | 29A1.4 | NK cells and subsets of ILCs |
| CD4 |  | RB705 | GK1.5 | CD4 T cells |
| CD3 |  | RB744 | 145-2C11 | T cells |
| CD279 | PD-1 | PE | J43 | Immune checkpoint, expressed on exhausted T cells and regulatory T cells |
| CD11b |  | SparkYG-593 | M1/70 | Myeloid cells |
| CD134 | OX-40 | PE-Dazzle594 | OX-86 | Co-stimulatory receptor on activated T cells |
| CD103 |  | PE-Fire640 | QA17A07 | Expressed on a subset of migratory cDC1s and CD8+ T cells, marker for regulatory CD8 T cells |
| Ly6C |  | SB yellow 720 | ER-MP20 | Monocytes, macrophages, and T cells. Associated with homing to lymph nodes |
| CD223 | LAG-3 | RY775 | C9B7W | Immune checkpoint, expressed on T cells |
| CX3CR1 |  | PE-Fire810 | SA011F11 | Expressed on lymphocytes, macrophages and monocytes. |
| FoxP3 |  | APC | FJK-16s | Transcription factor for Tregs |
| CD169 |  | eFluor660 | SER-4 | Macrophages |
| Ki67 |  | AF660 | SolA15 | Proliferation marker |
| MHC-II |  | AF700 | M5/114.15.2 | Antigen presenting cells |
| Amines |  | Z-NIR | - | Live/dead discriminator |

### 1.2 Background

The panel has been specifically developed and optimized for murine tumor tissue and can be applied on tumors derived from mice of different strains (Table 1). All experiments during panel development and validation were performed on a SONY ID7000 full spectrum flow cytometer with a 5-laser configuration (Table 3 and Figure 2). Performance of the final panel on multiple tumor types was evaluated on a SONY ID7000 6-laser full spectrum flow cytometer using a 5-laser configuration (Table 3). Upon selecting relevant markers, different fluorochrome and marker combinations were tested before determining the final panel of antibodies (Table 2 and 4). The finalized protocol included the following steps: A single cell suspension from flank tumors was obtained by a combination of enzymatic and mechanical dissociation. Mouse spleens were processed to a single cell suspension by mechanical disruption. Cells were stained with Zombie near-IR fixable viability stain and subsequently stained for extracellular markers for 90 minutes. Upon permeabilization and fixation, the cells were stained for intracellular and selected extracellular markers overnight. A detailed description of the final staining protocol and a list of materials can be found in section 2.3 and table 5. All antibodies were titrated to determine the concentrations that yielded optimal resolution and stain separation index (SSI) (Figure 3 and Table 6). Titrations of antibodies towards CD62L and TCF-1 were, in addition to the tumor tissue, also performed on splenocytes, due to low expression in the 4T1 tumor model (Figure 4 and Table 7). As part of the panel testing and optimization, antibodies with unsatisfactory performance were identified and replaced with more suitable alternatives (Figure 5 and Table 8). The spread between fluorochromes included in the final panel was determined and visualized in a spillover spread matrix (SSM) and a total spread matrix (TSM) (Figure 6). To determine the staining condition resulting in the best signal resolution, the effect of permeabilization and extended staining time to over-night was evaluated for several extracellular markers, revealing a marked improvement for various of these markers (Figure 7). Selected extracellular markers were therefore assigned to the intracellular staining step (Figure 7).

**Figure 2:**
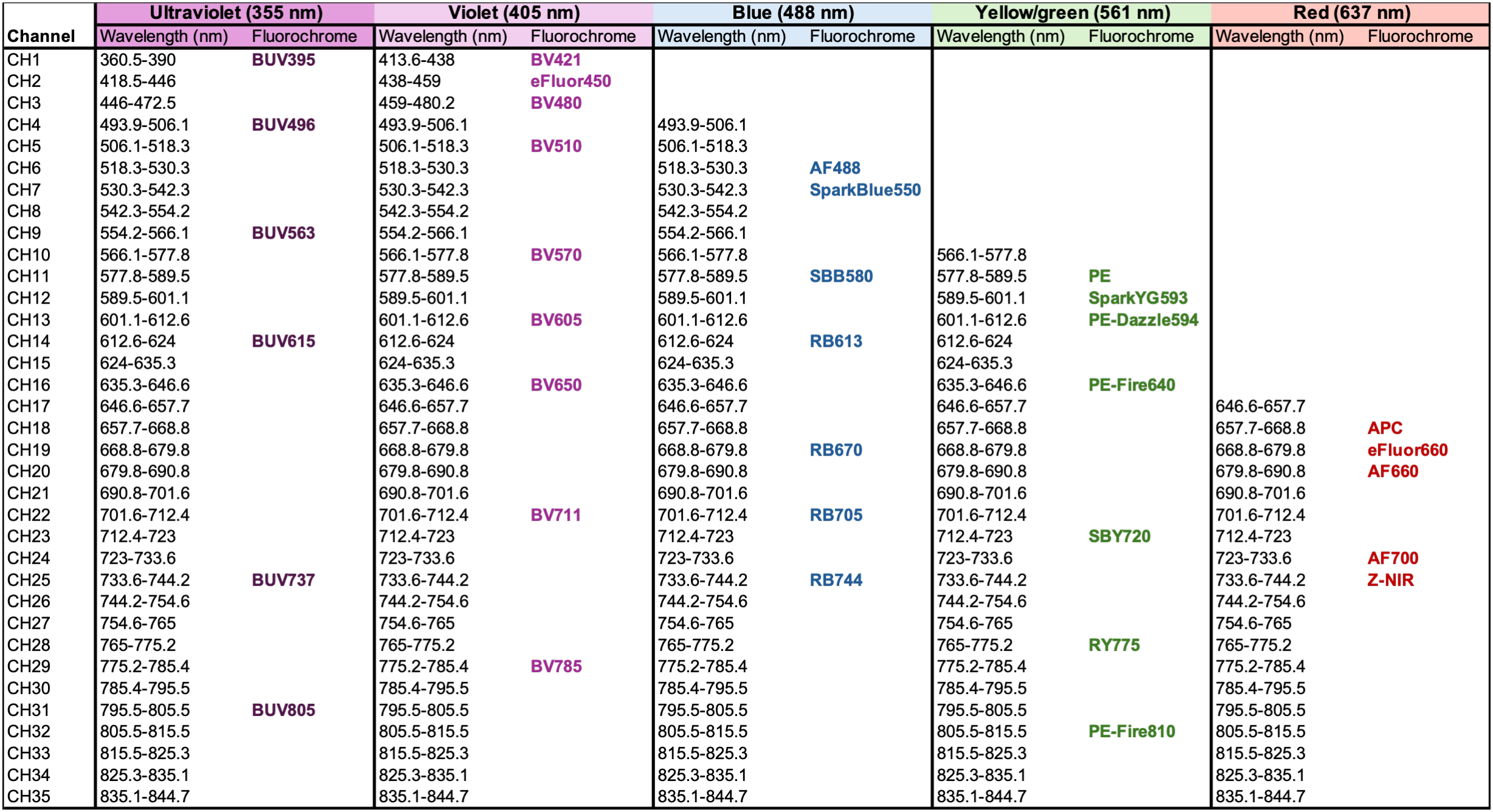
Laser and detector configurations on the SONY ID7000 5-laser spectral flow cytometer. Each fluorochrome included in the panel is assigned based on their maximum emission peak, according to the FluoroFinder Dye Directory.

**Figure 3:**
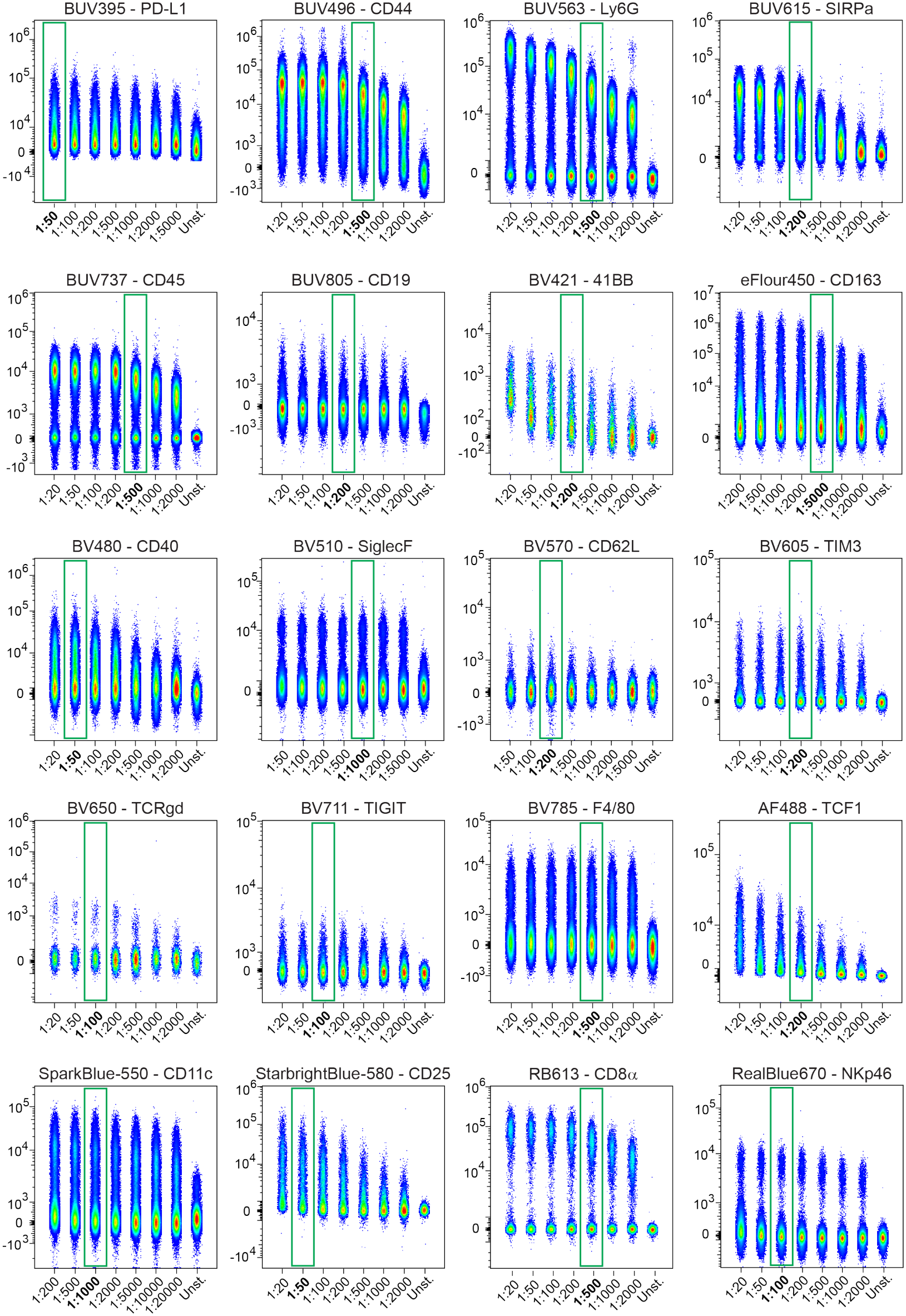
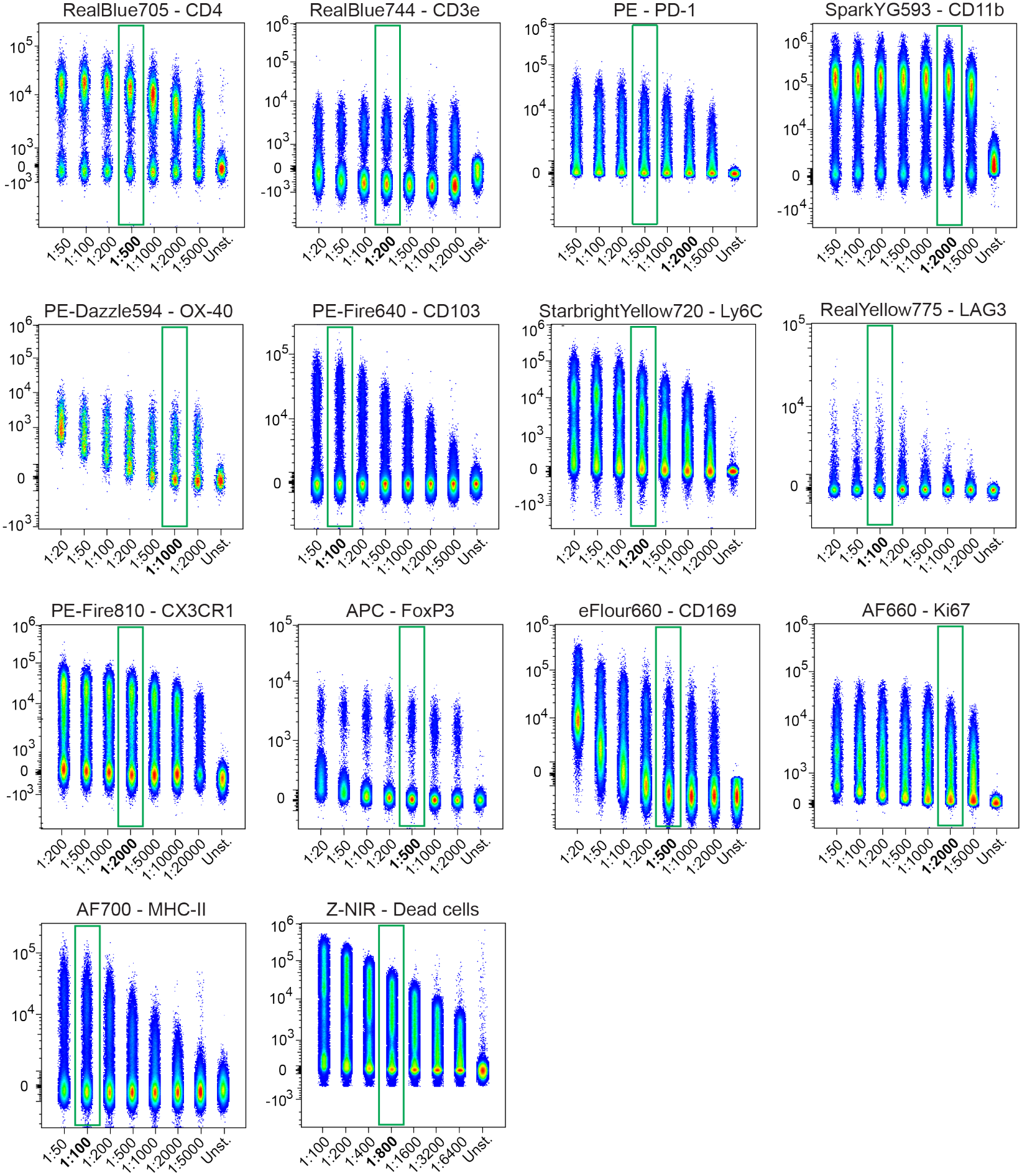
Titration of panel antibodies on tumor cells. The plots represent populations that have been pre-gated to only include live CD45+ single cells (PD-L1, CD44, Ly6G, SIRPa, CD19, CD163, CD40, SiglecF, F4/80, CD11c, NKp46, CD3, CD11b, CD103, Ly6C, CX3CR1, FoxP3, CD169, Ki67, MHC-II) or live CD45+CD3+ single cells (41BB, CD62L, TIM-3, TCRgd, TIGIT, TCF-1, CD25, CD8a, CD4, PD-1, OX-40, LAG-3). The plot for CD45 show the live single cell population and the plot for NIR show the single cell population. Green boxes indicate selected titer. Unst. = unstained.

**Figure 4:**
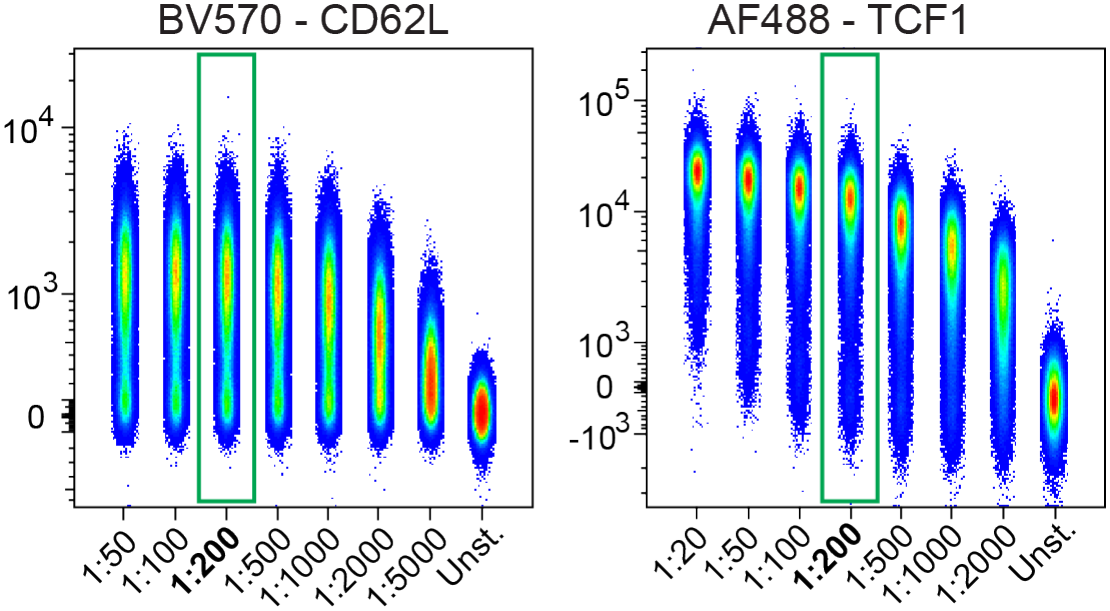
Titration modifications. Antibodies toward CD62L and TCF-1 were titrated on freshly isolated splenocytes. The shown populations how been pre-gated to only include live CD3+ single cell events. Green boxes indicate selected titers. Unst = unstained.

**Figure 5:**
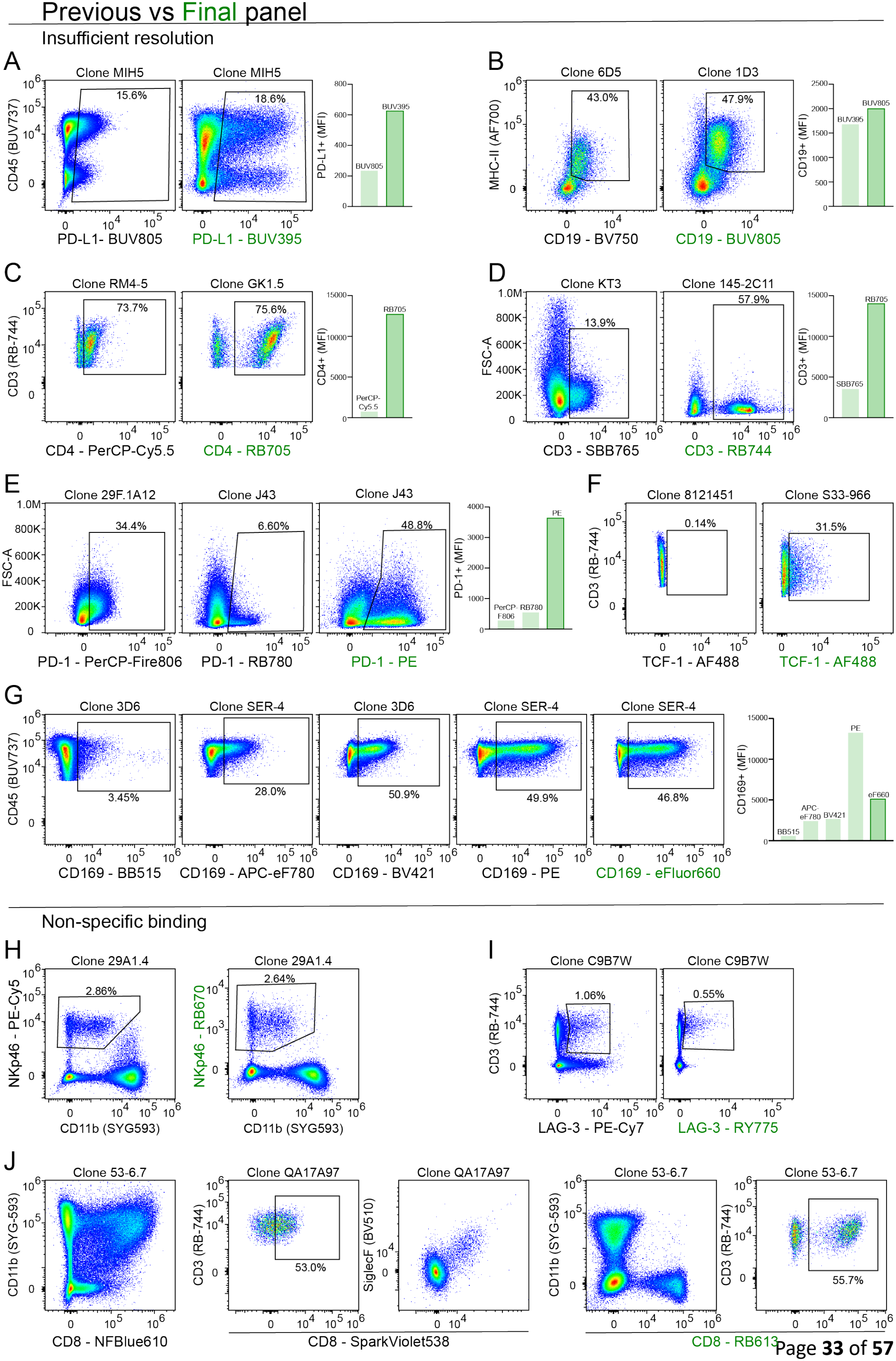
Replacement of fluorochrome or/and antibody clone improve resolution. Various antibodies were tested and optimized during the panel design process. The replaced antibodies and arguments for this can be assessed in Table S2. Staining of PD-L1 (1:320), CD4 (1:500), PD-1 (PerCP-F806 1:80, RB780 1:20, PE 1:500), TCF-1 (1:200), CD169 (BB515 1:20, others 1:100), NKp46 (1:200) and LAG3 (1:20) were tested on tumor cells (A, C, E-I), CD3 (1:20) staining on anti-CD3^+^, anti-CD28^+^ activated T cells from murine spleen (D) or CD19 (1:160) and CD8 (NFB610 1:20, SpV538 1:100, RB613 1:200) staining on a combination of both tumor cells and splenocytes (B, J). Panels A-G, include graphs that compare Mean Fluorescent Intensity (MFI) values of the positive population for each antibody. Antibody-fluorochrome combinations used in the final panel are indicated by a dark green color.

**Figure 6:**
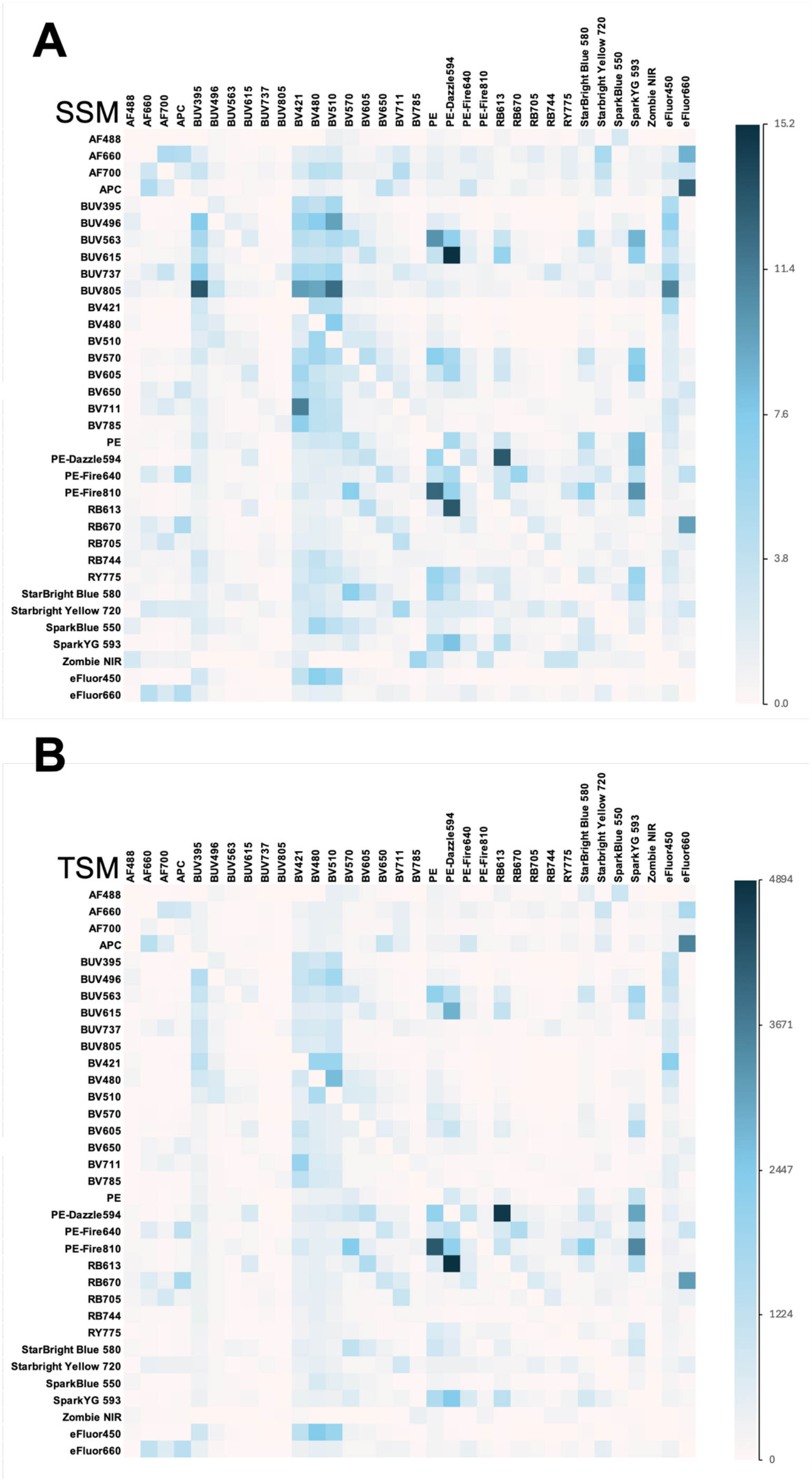
**A**, Spillover spreading matrix (SSM) and **B**, total spread matrix (TSM) of the fluorochromes included in the final panel. Values were calculated from the same single stain beads used for spectral unmixing of the full stained sample. Matrices were generated in FlowJO v. 10.10.0. Autofluorescence parameters were excluded from the analysis. The greatest spillover spread was observed from BUV615 into PE-Dazzle594 (SS: 15.21) and between PE-Dazzle594 and RB613 (SS: 13.26). The greatest total spillover spread was observed between RB613 and PE-dazzle594 (TSS:4893.69 and 4781.09) and PE-Fire810 and PE (TSS: 4275.3).

**Figure 7:**
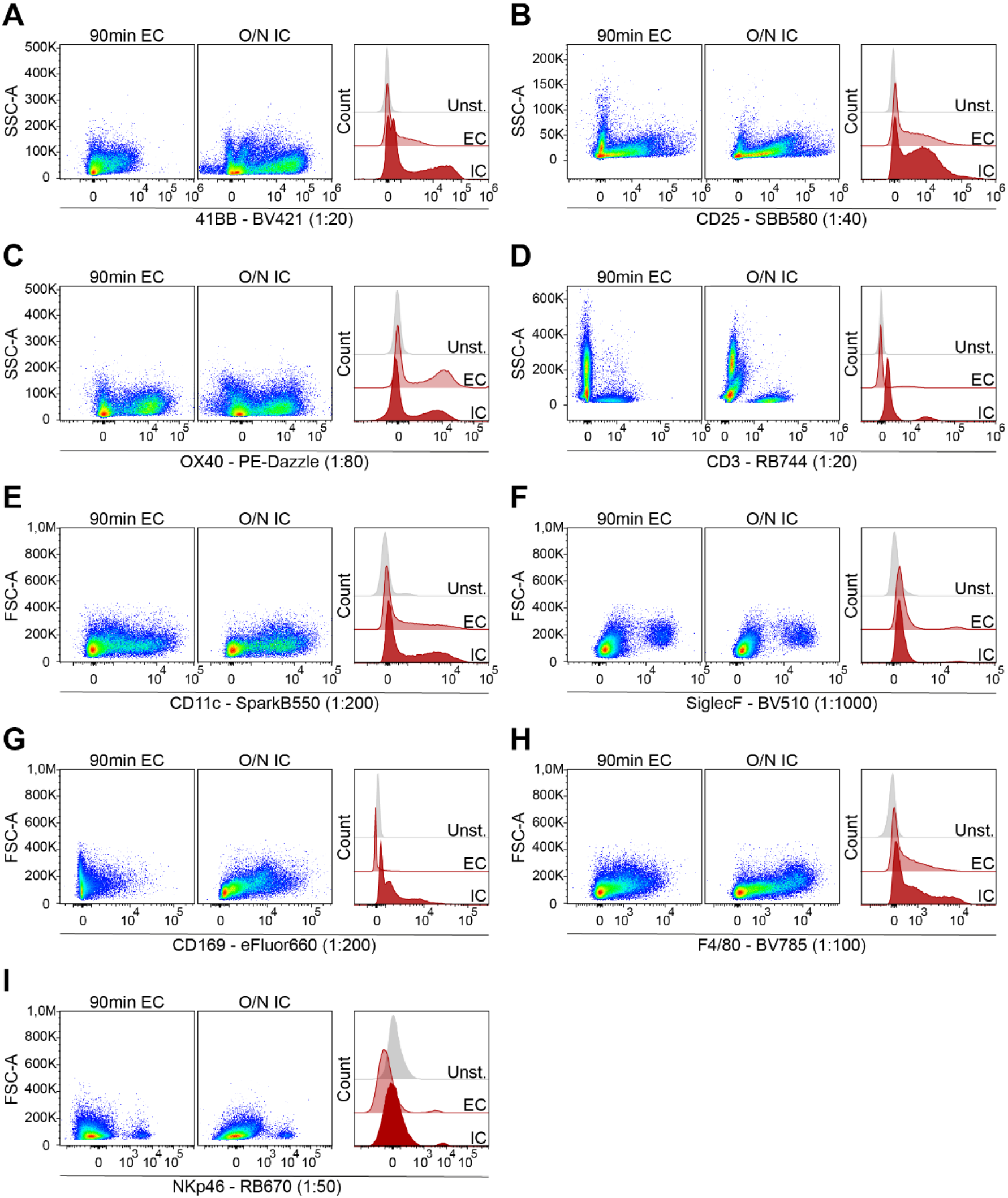
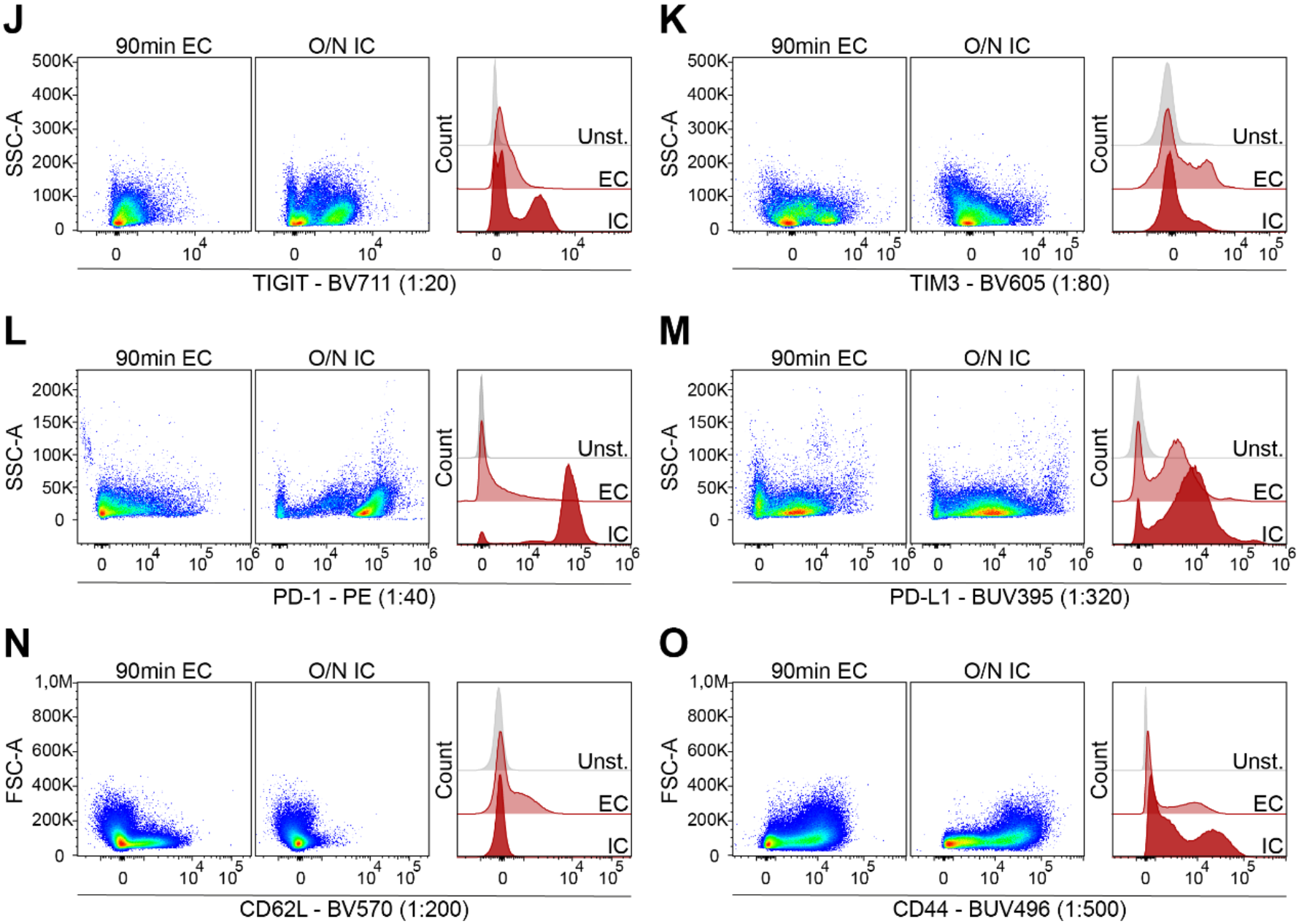
Increased discrimination with intracellular (IC) overnight (O/N) stain versus 90 min extracellular (EC) stain for selected markers. **A-C**, Staining of 41BB (1:20), CD25 (1:40) and OX40 (1:80) on anti-CD3+, anti-CD28+ activated T cells from murine spleen. **D-I,** staining CD3 (1:20), CD11c (1:200), SiglecF (1:1000), CD169 (1:200), F4/80 (1:100) and NKp46 (1:50) on 4T1 tumor cells. Cells were stained with the indicated extracellular markers for 90 min cold or O/N (approximately 16 hours) cold, following fixation and permeabilization of the cells. Antibody concentrations were selected based on initial 90 min EC titrations. Overlayed histograms illustrate the difference in antibody resolution of overnight IC stains compared with 90 min EC stains. Unst. = unstained. **J-M**, Staining of TIGIT (1:20), TIM3 (1:80), PD-1 (1:40) and PD-L1 (1:320) on anti-CD3, anti-CD28 activated T cells from murine spleen. **N-O,** staining CD62L (1:200) and CD44 (1:500) on 4T1 tumor cells. Cells were stained with the indicated extracellular markers for 90 min cold or O/N (approximately 16 hours) cold, following fixation and permeabilization of the cells. Antibody concentrations were selected based on initial 90 min EC titrations. Overlayed histograms illustrate the difference in antibody resolution of overnight IC stains compared with 90 min EC stains. Unst. = unstained.

**Table 3:** Instrument configurations.

|  |  |
|---|---|
| **Instrument** | 5-laser ID7000 Spectral Cell Analyser (SONY biotechnology) |
| **Software** | ID7000 Software version 2.0.2 (SONY biotechnology) |
| **Run mode** | Standardized mode |
| **Excitation lasers** | Spatially separated<br>637 nm (Laser power 140 mW)<br>355 nm (Laser power 50 mW)<br>488 nm (FSC and SSC. Laser power 150 mW)<br>561 nm (Laser power 100 mW)<br>405 nm (Laser power 100 mW) |
| **Detectors** | Photon multiplier tubes (PMTs)<br>32-channel, single-channel and IR-sensitive single-channel |
| **PMT number and emission range per laser** | 637 nm laser : 19 PMTs ranging 640 nm – 840 nm<br>355 nm laser: 35 PMTs ranging 360 nm – 840 nm<br>488 nm laser: 32 PMTs ranging 490 nm – 840<br>561 nm laser: 26 PMTs ranging 565 nm – 840 nm<br>405 nm laser: 35 PMTs ranging 410 nm – 840 nm |
| **Quality Control** | Weekly: 8 peak beads (SONY biotechnology, cat. AE700522<br>Daily: AlignCheck beads (SONY biotechnology, cat. AE700510) |

**Table 4:** Commercial panel reagents used for OMIP-XXX.

| **Staining step** | **Specificity** | **Alternative nomenclature** | **Fluorochrome** | **Dilution** | **Vendor** | **Catalogue number / RRID** | **Clone** | **Uniprot entry name** |
|---|---|---|---|---|---|---|---|---|
| **Live/dead** |  |  | Zombie-NIR | 1:800 | BioLegend | 423105 / | - |  |
| **Staining batch 1 (EC 90 min)** | CD274 | PD-L1 | BUV395 | 1:50 | BD Optibuild | 745616/ AB_2743120 | MIH5 | PD-L1: Q9EP73, PD1L1_MOUSE |
|  | CD44 |  | BUV496 | 1:500 | BD Optibuild | 741057/ AB_2870671 | IM7 | CD44: P15379, CD44_MOUSE |
|  | Ly6G |  | BUV563 | 1:500 | BD Horizon | 612921/ AB_2870206 | 1A8 | Ly6G: P35461, LY6G_MOUSE |
|  | CD172 | SIRPα | BUV615 | 1:200 | BD Optibuild | 751214/ AB_2875236 | P84 | CD172: P97797, SHPS1_MOUSE |
|  | CD45 |  | BUV737 | 1:500 | BD Optibuild | 748371/ AB_2872790 | 30-F11 | CD45: P06800, PTPRC_MOUSE |
|  | CD19 |  | BUV805 | 1:200 | BD Horizon | 568287/ AB_2916875 | ID3 | CD19: P25918, CD19_MOUSE |
|  | CD163 |  | eFluor450 | 1:5000 | Invitrogen | 48-1631-82/ AB_2815180 | TNKUPJ | CD163: Q2VLH6, CD163A_MOUSE |
|  | CD40 |  | BV480 | 1:50 | BD Optibuild | 746351/ AB_2743670 | 3/23 | CD40: P27512, TNR5_MOUSE |
|  | CD62L |  | BV570 | 1:200 | Sony | 1122165 | MEL-14 | CD62L: P18337, LYAM1_MOUSE |
|  | CD366 | TIM-3 | BV605 | 1:200 | BD OptiBuild | 747624/ AB_2744190 | 5D12/TIM-3 | CD366: Q8VIM0, HAVR2_MOUSE |
|  | TCRγδ |  | BV650 | 1:100 | BD Horizon | 563993/ AB_2738530 | GL3 | N/A |
|  | TIGIT |  | BV711 | 1:100 | BD Optibuild | 744214/ AB_2742063 | 1G9 | TIGIT: P86176, TIGIT_MOUSE |
|  | CD8α |  | RealBlue613 | 1:500 | BD Horizon | 571100/ AB_3686233 | 53-6.7 | CD8α: P01731, CD8A_MOUSE |
|  | CD4 |  | RealBlue705 | 1:500 | BD Horizon | 570257/ AB_3685618 | GK1.5 | CD4: P06332. CD4_MOUSE |
|  | CD279 | PD-1 | PE | 1:500 | Invitrogen | 12-9985-82/ AB_466295 | J43 | CD279: Q02242, PDCD1_MOUSE |
|  | CD11b |  | SparkYG-593 | 1:2000 | BioLegend | 101281/ AB_2892261 | M1/70 | CD11b: P05555, ITAM_MOUSE |
|  | CD103 |  | PE-Fire640 | 1:100 | BioLegend | 156917/ AB_2924487 | QA17A07 | CD103: Q60677, ITAE_MOUSE |
|  | Ly6C |  | SB yellow 720 | 1:200 | Bio-Rad | MCA2389SBY720/ AB_3100771 | ER-MP20 | Ly6C: P0CW03, LY6C2_MOUSE |
|  | CD223) | LAG-3 | RealYellow775 | 1:100 | BD Optibuild | 771951/ AB_3693771 | C9B1W | CD223: Q61790, LAG3_MOUSE |
|  | CX3CR1 |  | PE-Fire810 | 1:2000 | BioLegend | 149057/ AB_2936671 | SA11F11 | CX3CR1: Q9Z0D9, CX3C1_MOUSE |
|  | MHC-II |  | AF700 | 1:100 | Invitrogen | 56-5321-82/ AB_494009 | M5/114.15.2 | MHC-II: P14483, HB2A_MOUSE P14434, HA2B_MOUSE |
| **Staining batch 2 (IC ON)** |  |  |  |  |  |  |  |  |
|  | CD137 | 41BB | BV421 | 1:200 | BD Optibuild | 740033/ AB_2739805 | 1AH2 | CD137: P20334, TNR9_MOUSE |
|  | CD170 | SiglecF | BV510 | 1:1000 | BD Optibuild | 740158/ AB_2739911 | E50-2440 | SiglecF: Q920G3, SIGL5_MOUSE |
|  | F4/80 |  | BV785 | 1:500 | BioLegend | 123141/ AB_2563667 | BM8 | F4/80: Q61549, AGRE1_MOUSE |
|  | TCF-1 | TCF-7 | AF488 | 1:200 | BD Pharmingen | 567018/ AB_2916388 | S33-966 | TCF-1: Q00417, TCF7_MOUSE |
|  | CD11c |  | SparkBlue-550 | 1:1000 | BioLegend | 117365/ AB_2860633 | N418 | CD11c, Q9QXH4, ITAX_MOUSE |
|  | CD25 |  | SBB580 | 1:50 | Bio-Rad | MCA1260SBB580/ AB_3100098 | PC61.5.3 | CD25: P01590, IL2RA_MOUSE |
|  | CD335 | NKp 46 | RealBlue670 | 1:100 | BD Optibuild | 771553/ AB_3693384 | 29A1.4 | CD335: Q8C567, NCTR1_MOUSE |
|  | CD3e |  | RealBlue744 | 1:200 | BD OptiBuild | 757837/ AB_3689993 | 145-2C11 | CD3e: P22646, CD3E_MOUSE |
|  | CD134 | OX-40 | PE-Dazzle594 | 1:1000 | BioLegend | 119417/ AB_2566156 | OX-86 | CD134: P47741, TNR4_MOUSE |
|  | FoxP3 |  | APC | 1:500 | Thermo | 17-5773-82/ AB_469457 | FJK-16s | FoxP3: Q99JB6, FOXP3_MOUSE |
|  | CD169 |  | eFluor660 | 1:500 | Invitrogen | 50-5755-80/ AB_2574240 | SER-4 | CD169: Q62230, SN_MOUSE |
|  | Ki67 |  | AF660 | 1:2000 | Thermo | 606-5698-82/ AB_2896286 | SolA15 | Ki67: P46013, KI67_MOUSE |

**Table 5:** List of materials.

| **Material/reagents** | **Vendor** | **Catalog number** | **RRID** |
|---|---|---|---|
| Corning Matrigel Growth Factor Reduced | Corning | 354230 |  |
| ECM gel | Sigma-Aldrich | E1270 |  |
| HBSS | Gibco | 14175-053 |  |
| 6 well plate | Thermo Scientific | 140675 |  |
| Falcon tubes 15 ml and 50 ml | Sarstedt | 62.554.502/62.547.255 |  |
| RPMI | Sigma-Aldrich | R8758-500ML |  |
| UltraPure 0.5M EDTA | Invitrogen | 15575-038 |  |
| Petri dishes (60 mm) | Sarstedt | 833,901 |  |
| Razor blades | VWR | 55411-055 |  |
| Tumor dissociation kit, mouse | Miltenyi Biotec | 130-096-730 |  |
| GentleMACS C tubes | Miltenyi Biotec | 130096334 |  |
| Miltenyi Octo Dissociator | Miltenyi Biotec | 130-096-427 |  |
| ACK lysing buffer | Gibco | A10492-01 |  |
| Solution 18 | Chemometec | 910-3018 |  |
| NucleoCounter NC-250 | Chemometec | 900-0251 |  |
| Sterile cell strainers (70 um nylon mesh) | Fisherbrand | 22363548 |  |
| 96-well plates V-bottom | Sarstedt | 821,583 |  |
| Dulbecco's Phosphate Buffered Saline (PBS) | Biowest | L0615-500 |  |
| Fetal Bovine Serum (FBS) | Sigma-Aldrich | F9665 |  |
| Sodium Azide (10%) | AMPLIQON | AMPQ52300.0100 |  |
| Brilliant Stain Buffer Plus | BD Horizon | 566385 | AB_2869761 |
| Purified rat anti-mouse CD16/32 (FC block) | BD Bioscience | 553142 | AB_394657 |
| True-stain Monocyte Blocker | BioLegend | 426103 |  |
| AbC Total Antibody Compensation Beads | Invitrogen | A10497 |  |
| ArC reactive beads | Invitrogen | A10346A |  |
| eBioscience FOXP3/Transcription factor staining buffer set | Invitrogen | 00-5523-00 |  |
| Filters with cell-strainer cap | Falcon |  |  |

**Table 6:** Tumor SSI heatmap.

| **Flurochrome** | **Marker** | **SSI pr increasing amount of antibody (max-min)** |  |  |  |  |  |  | **Reason for choosen antibody titer** |
|---|---|---|---|---|---|---|---|---|---|
| BUV395 | PD-L1 | **3.9** | **3.8** | **3.7** | **3.7** | **3.8** | **3.8** | **4.0** | Highest frequency of positive cells |
| BUV496 | CD44 | **11.6** | **13.2** | **16.4** | **17.0** | **16.5** | **11.3** | **10.6** | High SSI and reduced spread of the negative population |
| BUV563 | Ly6G | **390.8** | **396.9** | **314.0** | **250.7** | **117.4** | **65.5** | **41.8** | High SSI and lowest spread of the negative population |
| BUV615 | SIRPα | **11.7** | **10.0** | **7.8** | **8.0** | **5.0** | **5.1** | **3.2** | Reduced spread of the negative population and good separation of positive cells |
| BUV737 | CD45 | **65.5** | **59.8** | **65.8** | **60.6** | **52.5** | **36.0** | **25.1** | High SSIs and to reduce spread into other markers |
| BUV805 | CD19 | **4.6** | **4.5** | **4.4** | **4.3** | **3.8** | **3.3** | **2.7** | Minimal difference in SSIs. |
| BV421 | 41BB | **5.5** | **5.9** | **5.9** | **5.6** | **4.9** | **4.0** | **3.2** | Similar SSIs and reduced spread of the negative population (of CD3+ T cells) |
| eFlour450 | CD163 | **32.1** | **35.6** | **36.7** | **34.0** | **26.5** | **20.1** | **14.2** | High SSI and reduced spread of the negative population |
| BV480 | CD40 | **4.7** | **5.0** | **4.3** | **3.6** | **2.7** | **2.6** | **2.9** | Highest SSI |
| BV510 | SiglecF | **15.7** | **16.1** | **16.9** | **16.2** | **16.7** | **15.7** | **13.9** | High SSI and reduced spread of the negative population |
| BV570 | CD62L | **4.2** | **4.2** | **4.1** | **4.2** | **4.1** | **3.5** | **3.2** | *Final titer decided in combination with spleen titration, see table S4* (of CD3+ T cells) |
| BV605 | TIM-3 | **7.8** | **8.9** | **7.9** | **7.9** | **7.4** | **6.5** | **6.3** | Small decrease in SSI but similar frequency of positive cells (of CD3+ T cells) |
| BV650 | TCRgd | **37.3** | **24.2** | **24.4** | **17.7** | **9.9** | **6.2** | **5.2** | High SSI and similar frequency of positive cells (of CD3+ T cells) |
| BV711 | TIGIT | **3.5** | **3.8** | **3.8** | **3.8** | **3.6** | **3.3** | **3.1** | Highest SSI and frequency of positive cells (of CD3+ T cells) |
| BV785 | F4/80 | **9.4** | **9.1** | **7.7** | **6.7** | **4.6** | **3.9** | **3.1** | Small decrease in SSI but fine separation and similar frequency of positive cells |
| AF488 | TCF-1 | **9.7** | **5.1** | **4.7** | **5.0** | **4.0** | **4.2** | **4.4** | Similar SSIs and reduced spread of the negative population (of CD3+ T cells) |
| SparkBlue-550 | CD11c | **20.0** | **20.4** | **20.8** | **19.7** | **17.2** | **15.2** | **13.1** | Highest SSI |
| SBB580 | CD25 | **12.3** | **12.5** | **10.6** | **9.2** | **6.0** | **4.6** | **4.1** | Highest SSI (of CD3+ T cells) |
| RB613 | CD8α | **470.1** | **443.4** | **432.3** | **356.3** | **242.2** | **166.8** | **99.3** | High SSI and no apparant gain of increasing the titer (of CD3+ T cells) |
| RB670 | NKp46 | **26.4** | **42.6** | **47.6** | **48.8** | **44.1** | **37.3** | **31.9** | High SSI and reduced spread of the negative population |
| RB705 | CD4 | **34.3** | **43.6** | **38.9** | **28.6** | **24.5** | **14.9** | **7.0** | High SSI and similar frequency of positive cells (of CD3+ T cells) |
| RB744 | CD3 | **10.8** | **12.3** | **12.8** | **12.1** | **11.0** | **9.7** | **8.8** | High SSI and similar frequency of positive cells |
| PE | PD-1 | **11.3** | **10.8** | **10.4** | **10.9** | **9.8** | **9.2** | **7.1** | Minimal difference in SSIs (of CD3+ T cells) |
| SparkYG-593 | CD11b | **93.5** | **94.4** | **91.0** | **90.0** | **88.1** | **86.2** | **60.4** | High SSI with no apparent gain of increasing the titer |
| PE-Dazzle594 | OX-40 | **5.0** | **5.3** | **6.7** | **8.0** | **8.9** | **10.0** | **8.3** | Highest SSI (of CD3+ T cells) |
| PE-Fire640 | CD103 | **41.2** | **38.8** | **31.4** | **20.2** | **13.2** | **8.7** | **5.0** | High SSI and similar frequency of positive cells |
| SB yellow 720 | Ly6C | **22.3** | **21.0** | **21.5** | **14.8** | **12.3** | **11.5** | **8.2** | Reduced spread of the negative population, fine separation of positive cells |
| RY775 | LAG-3 | **8.1** | **8.2** | **7.8** | **7.0** | **5.3** | **4.4** | **4.1** | High SSI and similar frequency of positive cells (of CD3+ T cells) |
| PE-Fire810 | CX3CR1 | **37.1** | **31.2** | **29.3** | **30.1** | **23.4** | **18.7** | **13.6** | High SSI with no apparent gain of increasing the titer |
| APC | FoxP3 | **29.3** | **50.5** | **44.8** | **41.1** | **32.4** | **24.1** | **21.8** | High SSI and reduced spread of the negative population |
| eFlour660 | CD169 | **17.0** | **14.6** | **13.4** | **11.6** | **7.4** | **5.7** | **5.5** | Reduced spread of the negative population, fine separation of positive cells |
| AF660 | Ki67 | **3.6** | **4.3** | **5.3** | **7.1** | **8.6** | **9.4** | **8.5** | Highest SSI |
| AF700 | MHC-II | **30.7** | **24.5** | **17.1** | **10.3** | **6.1** | **4.2** | **3.9** | High SSI and reduced spread of the negative population |
| Z-NR | Live/Dead | **17.7** | **21.6** | **24.4** | **22.4** | **23.5** | **23.4** | **14.8** | High SSI and reduced spread of the negative population |

**Max** **Min**

**Table 7:** Spleen SSI heatmap.

| **Flurochrome** | **Marker** | **SSI pr increasing amount of antibody (max-min)** |  |  |  |  |  |  | **Reason for choosen antibody titer** |
|---|---|---|---|---|---|---|---|---|---|
| BV570 | CD62L | **9.1** | **9.9** | **9.2** | **8.9** | **8.3** | **5.9** | **3.4** | High SSI and reduced spread of negative population (of CD3+ T cells) |
| AF488 | TCF-1 | **13.3** | **19.7** | **21.6** | **19.9** | **9.6** | **7.3** | **4.8** | High SSI amd reduced spread of negative population (of CD3+ T cells) |

**Max** **Min**

**Table 8:**
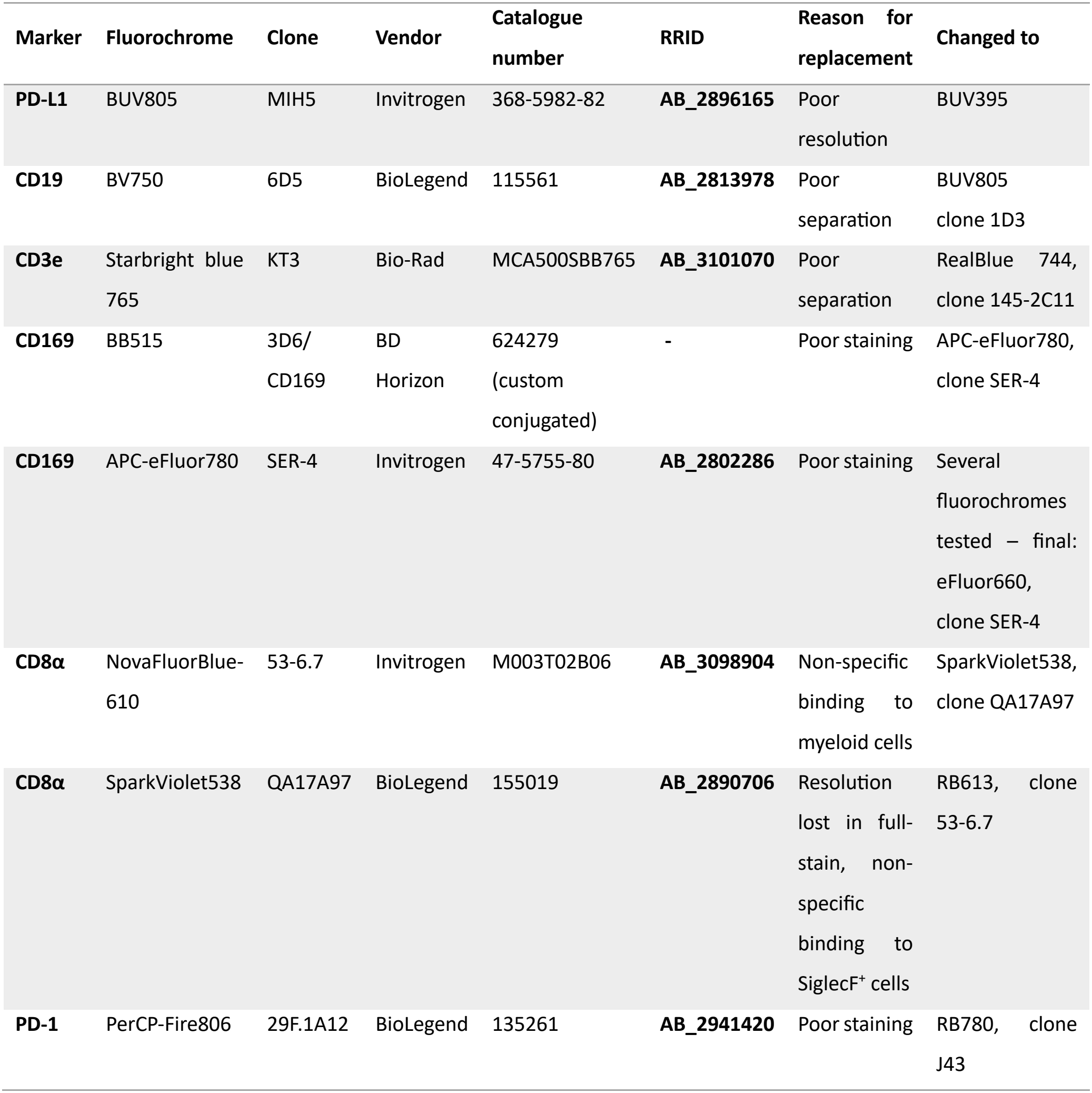
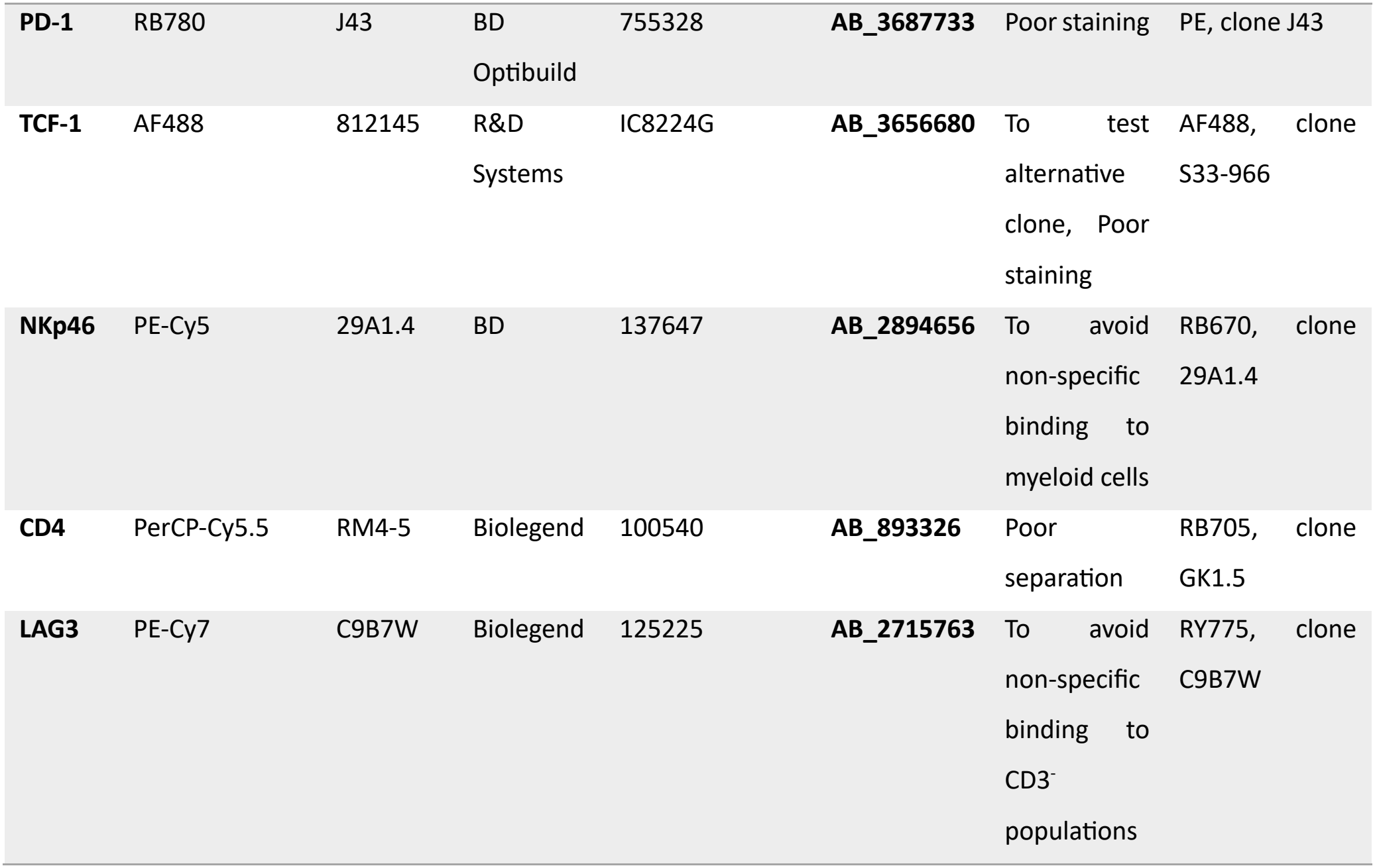
List of replaced antibodies.

| **Marker** | **Fluorochrome** | **Clone** | **Vendor** | **Catalogue number** | **RRID** | **Reason for replacement** | **Changed to** |
|---|---|---|---|---|---|---|---|
| **PD-L1** | BUV805 | MIH5 | Invitrogen | 368-5982-82 | **AB_2896165** | Poor resolution | BUV395 |
| **CD19** | BV750 | 6D5 | BioLegend | 115561 | **AB_2813978** | Poor separation | BUV805 clone 1D3 |
| **CD3e** | Starbright blue 765 | KT3 | Bio-Rad | MCA500SBB765 | **AB_3101070** | Poor separation | RealBlue 744, clone 145-2C11 |
| **CD169** | BB515 | 3D6/ CD169 | BD Horizon | 624279 (custom conjugated) | **-** | Poor staining | APC-eFluor780, clone SER-4 |
| **CD169** | APC-eFluor780 | SER-4 | Invitrogen | 47-5755-80 | **AB_2802286** | Poor staining | Several fluorochromes tested – final: eFluor660, clone SER-4 |
| **CD8α** | NovaFluorBlue-610 | 53-6.7 | Invitrogen | M003T02B06 | **AB_3098904** | Non-specific binding to myeloid cells | SparkViolet538, clone QA17A97 |
| **CD8α** | SparkViolet538 | QA17A97 | BioLegend | 155019 | **AB_2890706** | Resolution lost in full-stain, non-specific binding to SiglecF<sup>+</sup> cells | RB613, clone 53-6.7 |
| **PD-1** | PerCP-Fire806 | 29F.1A12 | BioLegend | 135261 | **AB_2941420** | Poor staining | RB780, clone J43 |
| **PD-1** | RB780 | J43 | BD Optibuild | 755328 | **AB_3687733** | Poor staining | PE, clone J43 |
| **TCF-1** | AF488 | 812145 | R&D Systems | IC8224G | **AB_3656680** | To test alternative clone, Poor staining | AF488, clone S33-966 |
| **NKp46** | PE-Cy5 | 29A1.4 | BD | 137647 | **AB_2894656** | To avoid non-specific binding to myeloid cells | RB670, clone 29A1.4 |
| **CD4** | PerCP-Cy5.5 | RM4-5 | Biolegend | 100540 | **AB_893326** | Poor separation | RB705, clone GK1.5 |
| **LAG3** | PE-Cy7 | C9B7W | Biolegend | 125225 | **AB_2715763** | To avoid non-specific binding to CD3<sup>-</sup> populations | RY775, clone C9B7W |

Acquired data was unmixed using autofluorescence extraction (Figure 8) and single stained compensation beads, followed by manual adjustments to the unmixing matrix to ensure prober population discrimination (Figure 9). Optimization of the panel was based on the 4T1 and E0771 breast cancer models, and the Yummer.G melanoma model were included to test the performance of the panels across different tumor tissues. Comparison between full stain and single stain samples showed a good preservation of the resolution in the full stain sample for most markers (Figure 10).

**Figure 8:**
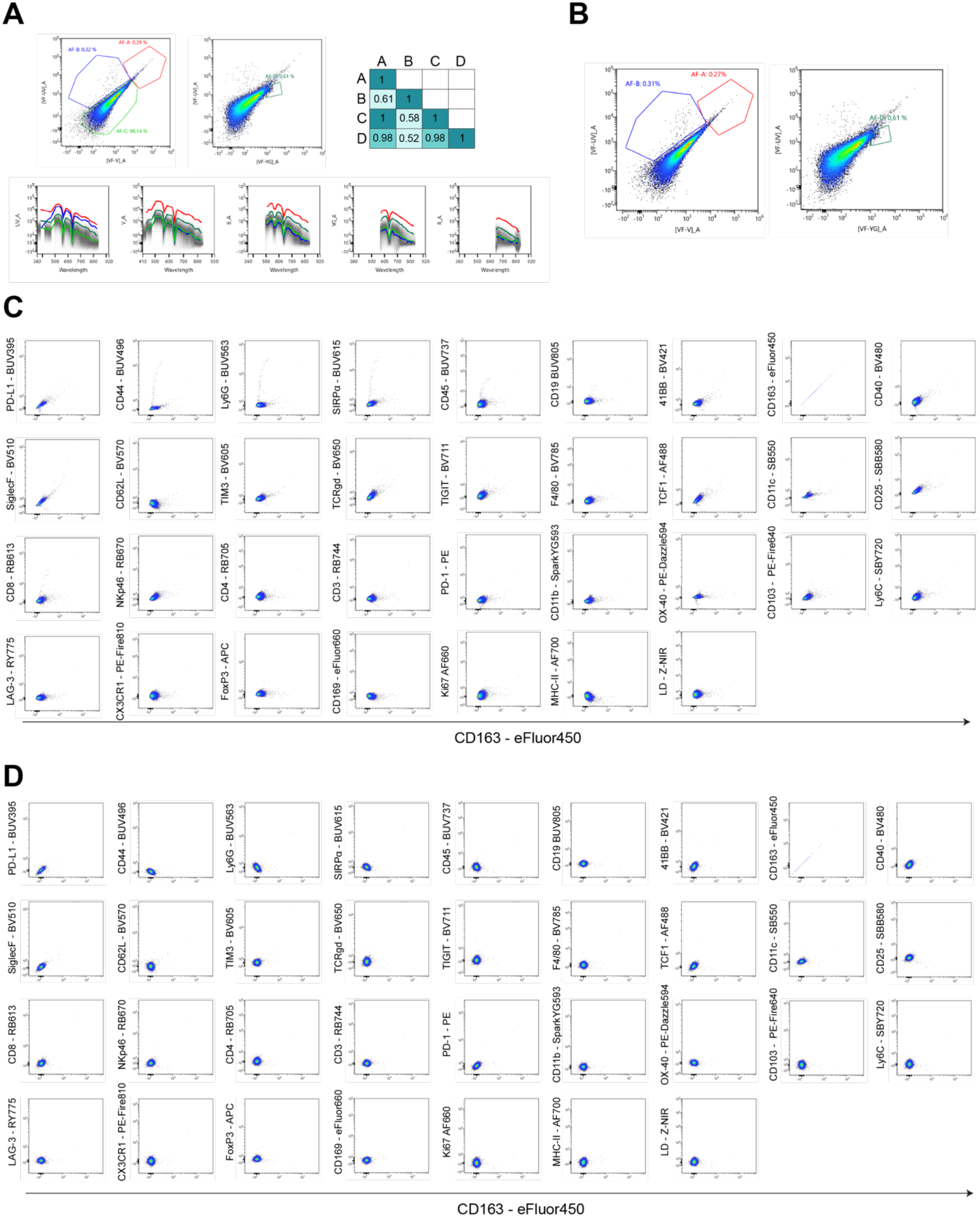
Autofluorescent extraction and correction on the SONY ID7000**. A,** Determination of autofluorescent (AF) populations on an unstained 4T1 tumor sample in the AF finder tool available within the SONY ID7000 software. **B,** The final AF gates used for spectral unmixing of the full stained 4T1 tumor sample. **C,** unstained tumor sample unmixed without AF corrections visualized with CD163-eFluor450 on the x-axis and all other fluorochromes of the panel presented on the Y-axis. **D,** similar plots assigned with the three defined AF gates, show that the majority of AF signals were successfully extracted.

**Figure 9:**
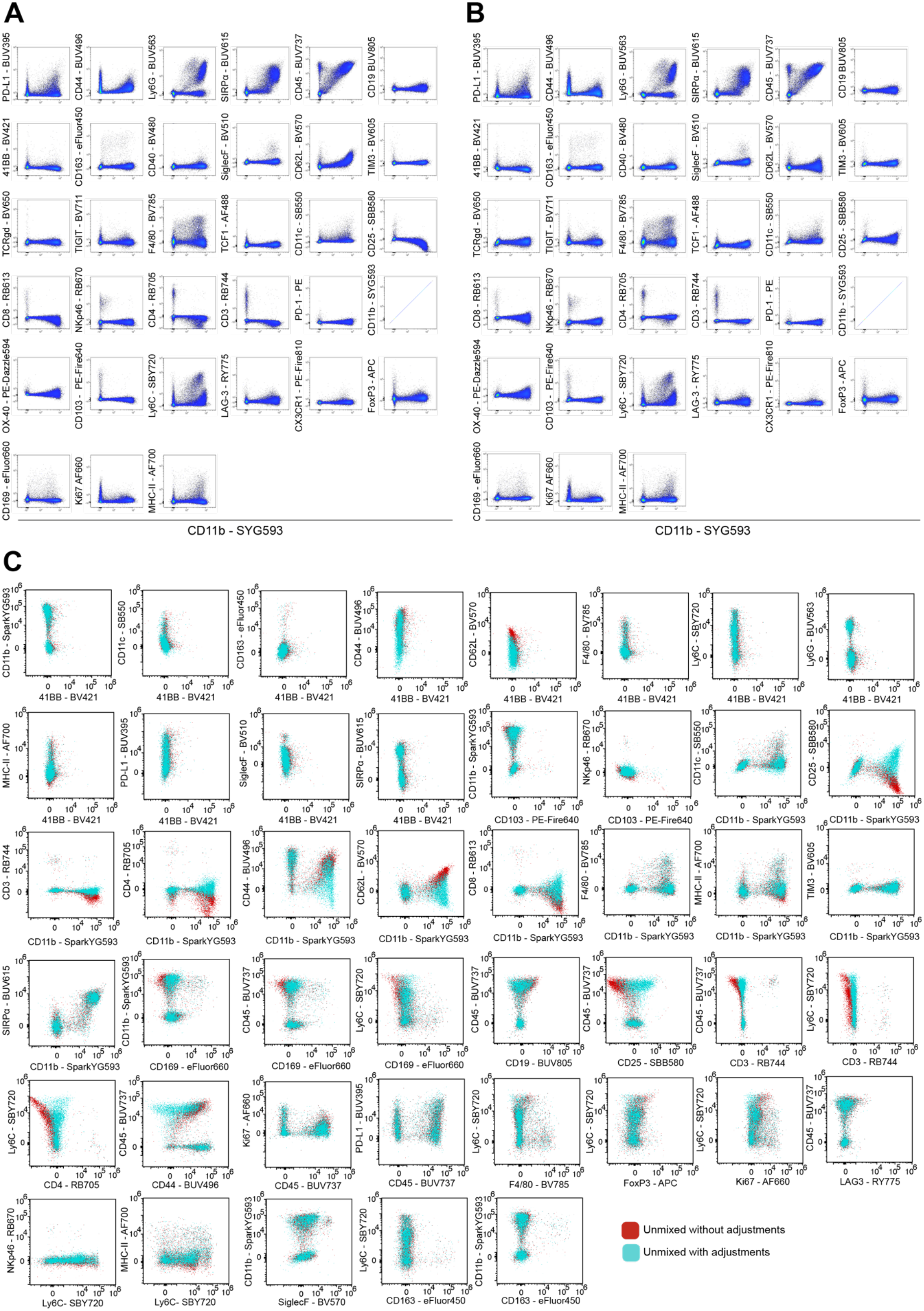
Unmixing accuracy and adjustments: A, B, Plots visualizing unmixing accuracy in in the ID7000 software. Unmixing was performed on live, single cells. **A**, Raw unmixed data with CD11b-SparkYG593 as an example on the x-axis, against all other fluorochromes in the panel presented on the y-axis. **B**, Results on the same plot after introducing manual unmixing adjustments. **C**, Plots depicting all manual adjustments made to the unmixing matrix. Red plots illustrate the unmixed data generated by the SONY ID7000 software, overlayed with the manual corrected data as blue plots.

**Figure 10:**
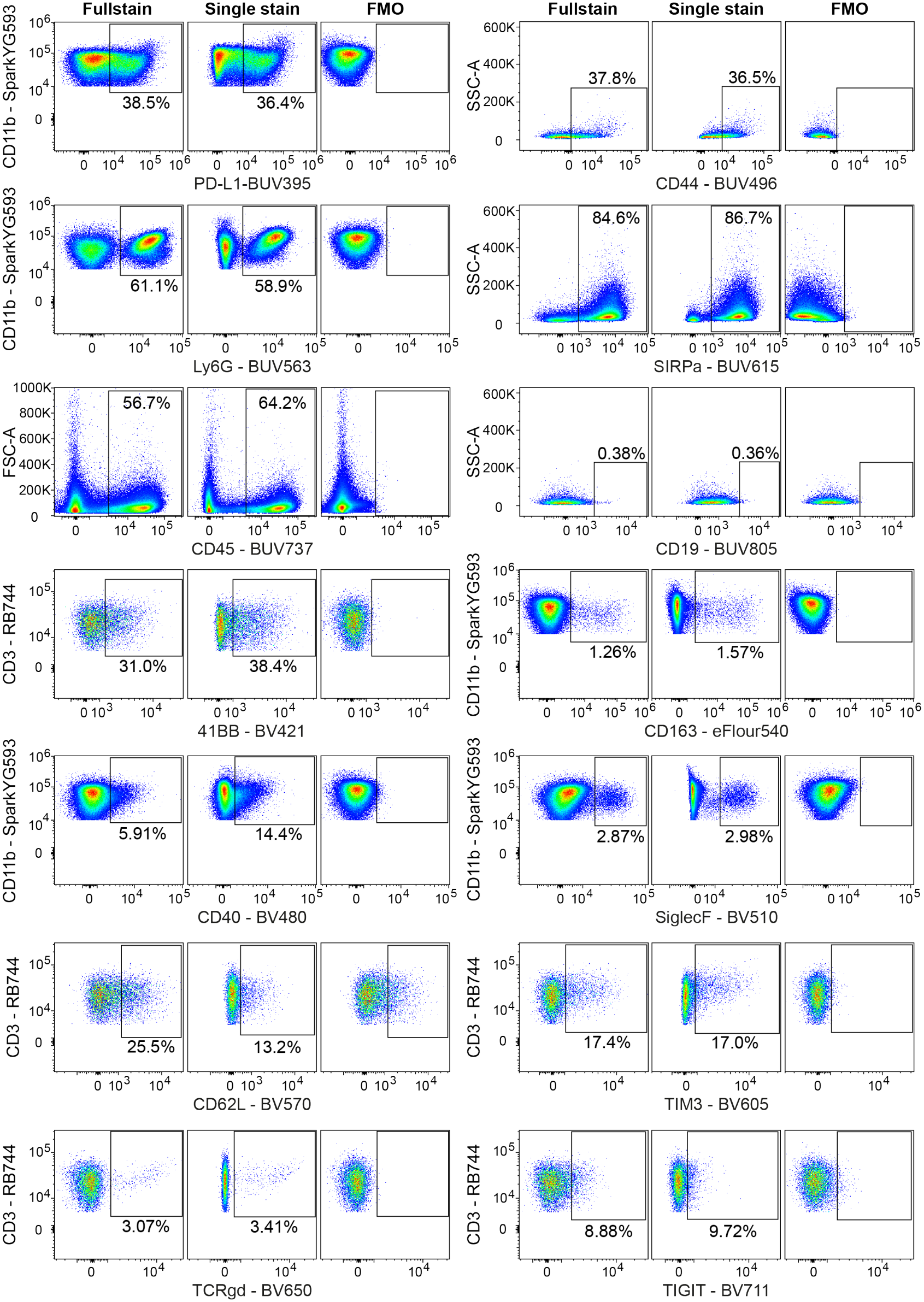
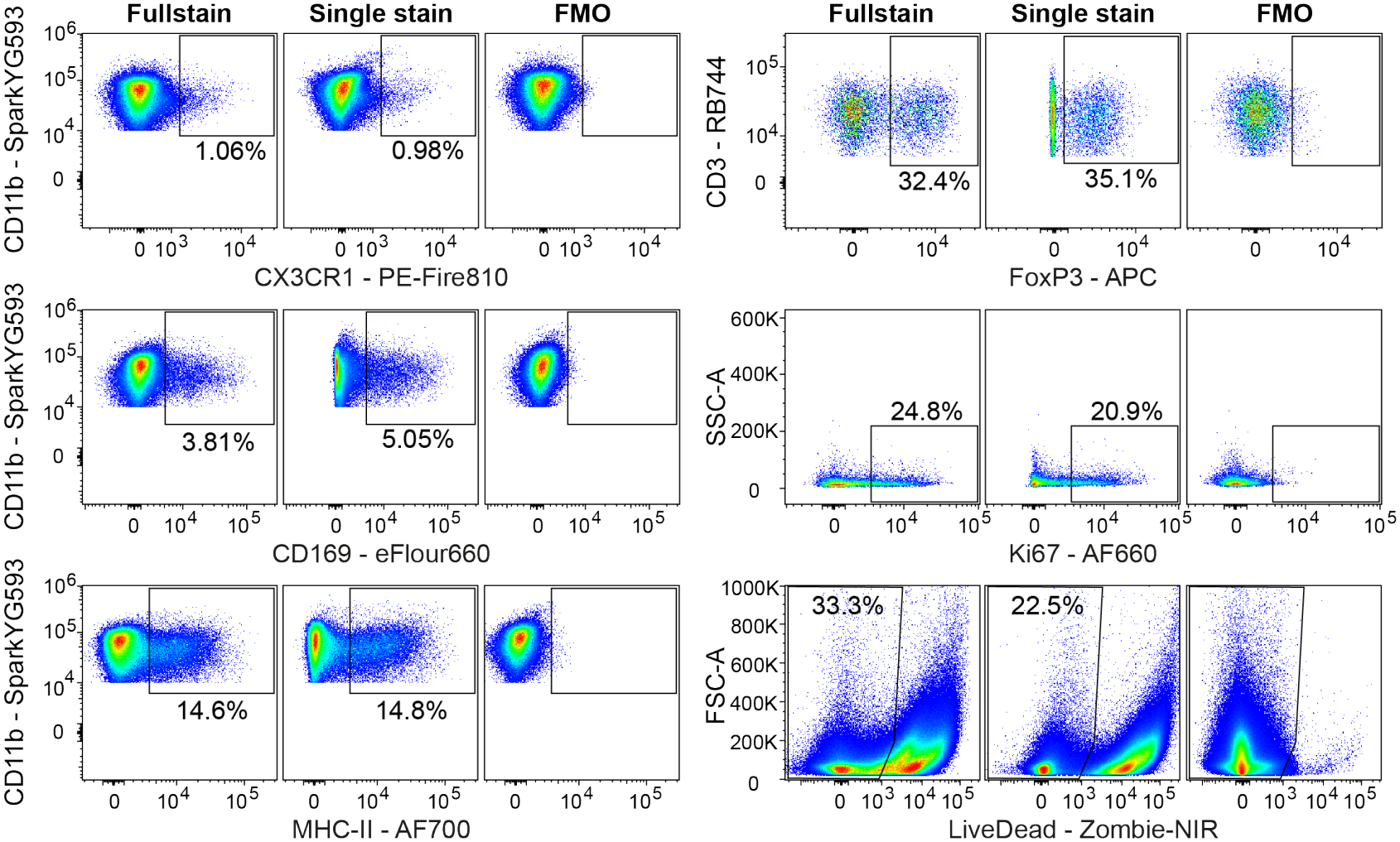
Single vs full-stain validation of the complete 34-color panel using cells from 4T1 tumors. Fluorescence Minus One (FMO) controls were included for each marker to ensure proper gating. Numbers indicate percentages of Live, CD45^+^, single cells (CD3, CD11b, NKp46, SIRPa), CD11b+ cells (CD11c, CD40, CD163, CD169, CX3CR1, F4/80, Ly6C, Ly6G, MHC-II, PD-L1, SiglecF), CD11b- cells (CD19, CD44, Ki67), or of CD3^+^ cells (41BB, CD4, CD8a, CD25, CD62L, CD103, FoxP3, LAG-3, OX-40, PD-1, TCF-1, TCRgd, TIGIT, TIM-3).

To delineate immune cell subsets (Table 9), we applied the following gating strategy (Figure 1A). First, poor quality events and debris were excluded using the Peak Extraction and Cleaning Oriented Quality Control (PeacoQC) algorithm. Dead cells were excluded with a Zombie near-IR viability dye. All leukocytes were identified by high expression of CD45 and remaining cell aggregates/doublets were excluded on both FSC and SSC dimensions (area plotted against height). The following in-depth identification of immune cell subsets (Figure 1) was done as described in the sections below. To ensure accurate manual gating, we applied fluorescence minus one (FMO) controls for markers where the positive population was difficult to distinguish from the background (Figure 11). To ensure broad applicability, the full panel was next evaluated on 4T1 tumors (Figures 1, 11, 12, 13, and 14), tumors of the E0771 breast cancer model (Figures 1, 12, 13, and 14), tumors of the Yummer.G melanoma model (Figure 1) and spleens from both 4T1 or E0771 tumor-bearing mice (Figures 12 and 14), showing high biological variance of the immune cell populations across the different models. Finally, we performed dimensionality reduction using UMAP^2^ and overlayed the expression of the main lineage markers (Figure 14) to ensure the expression of these was restricted to separate clusters as we would expect.

**Figure 11:**
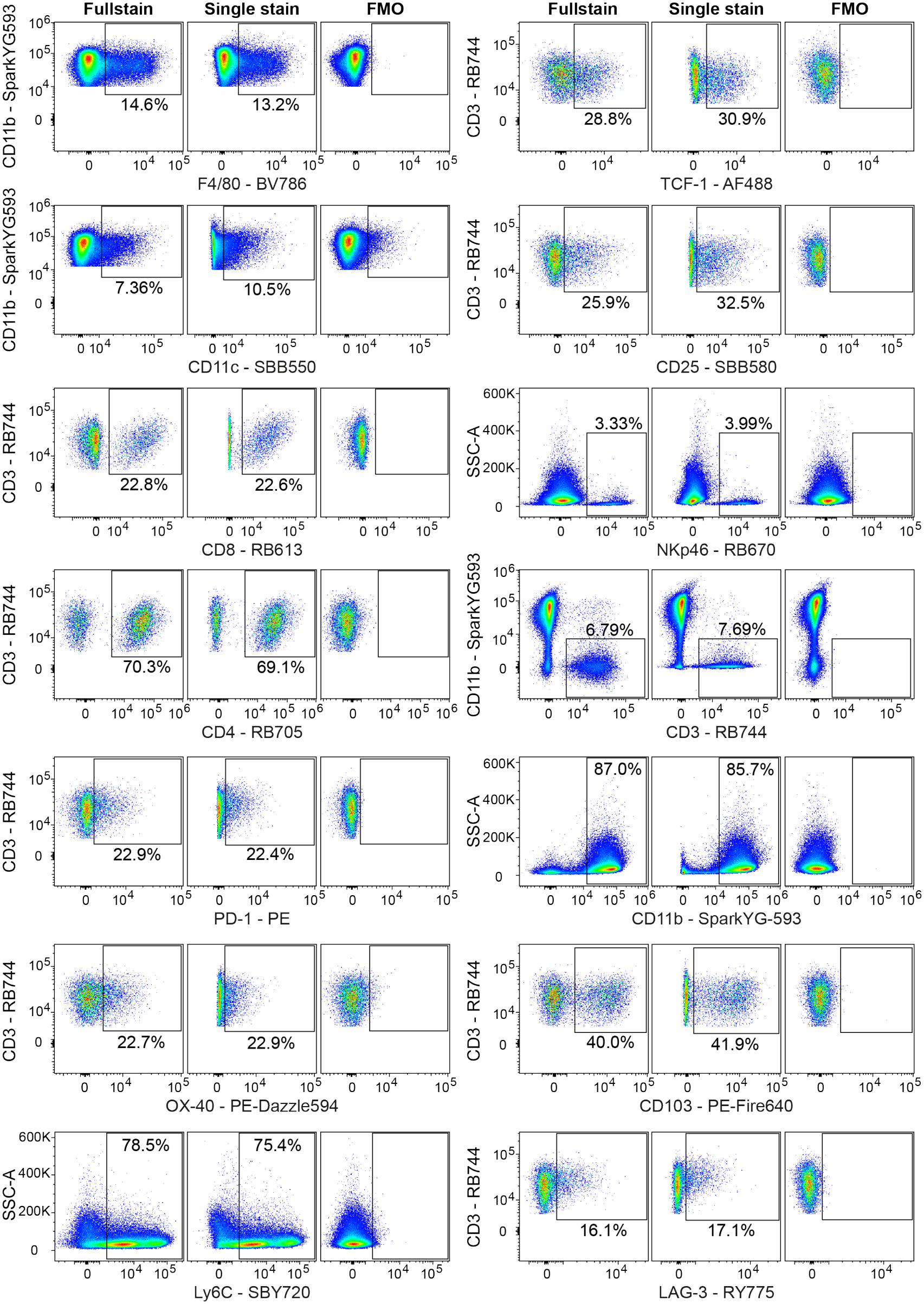
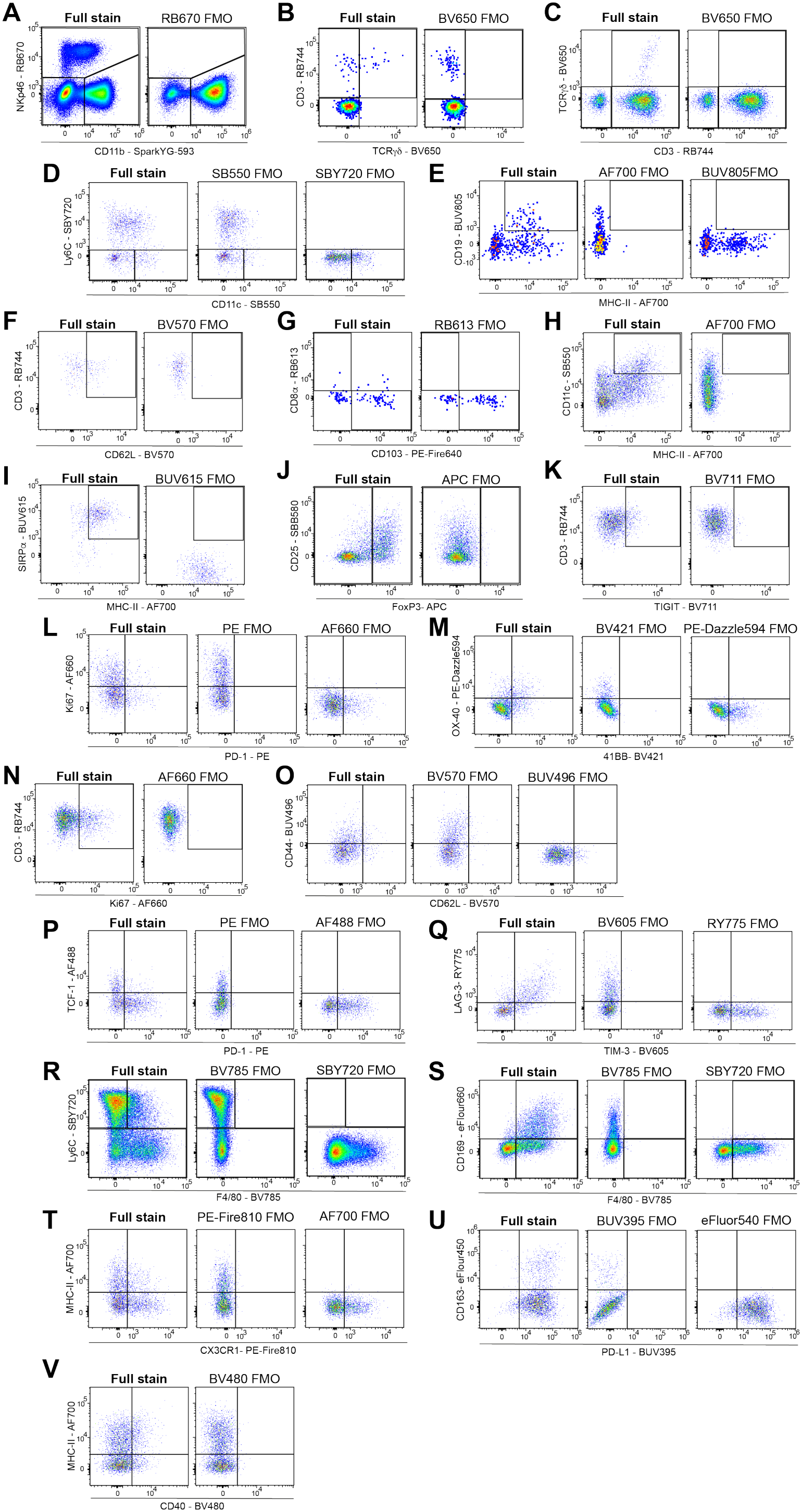
Fluorescence minus one (FMO)-guided gating. For gating of populations in Figure 1, FMO controls were prepared like the full stain sample, except that one antibody was omitted per control. The preceding data was processed and analyzed as described for the full stained sample. The figure shows examples of the usage of FMO-guided gating for identifying **A**, **B,** NKp46^+^ cells, **C**, TCRgd T cells, **D, G**, cDC1s (conventional dendritic cells 1), **E,** B cells, **F**, CD4/CD8 double negative (DN) T cells, **H**, **I**, cDC2s, **J, K, L**, regulatory T cells, **M, N**, CD4^+^ T helper cells, **O, P, Q,** CD8^+^ T cells, **R-V**, tumor associated macrophages.

**Figure 12:**
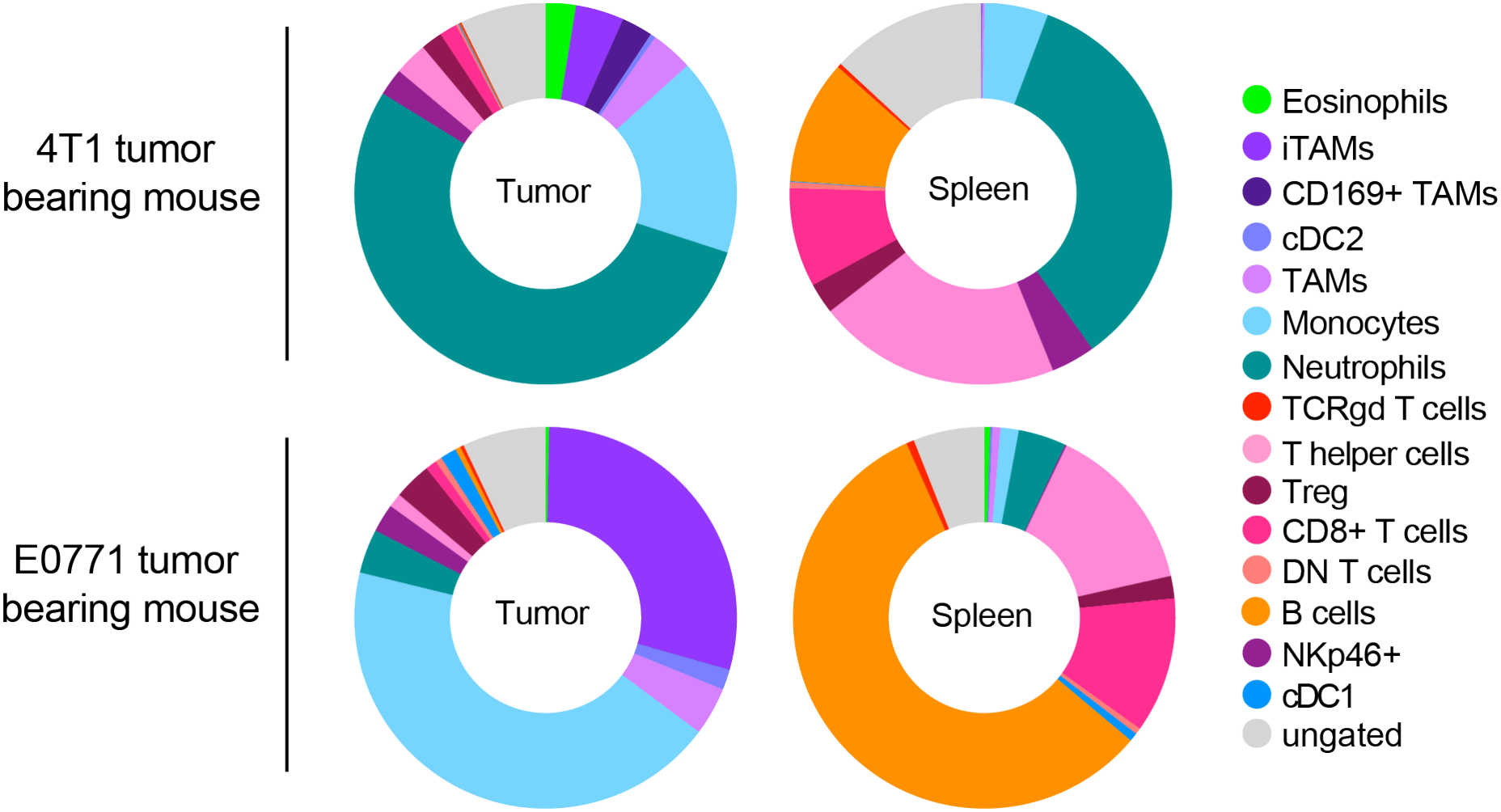
Distribution (% of Live, CD45+ single cells) of different immune cell populations in tumor and spleen tissue, respectively, from either 4T1- or E0771-bearing mice. The immune cell populations are defined by manual gating as shown in Figure 1A.

**Figure 13:**
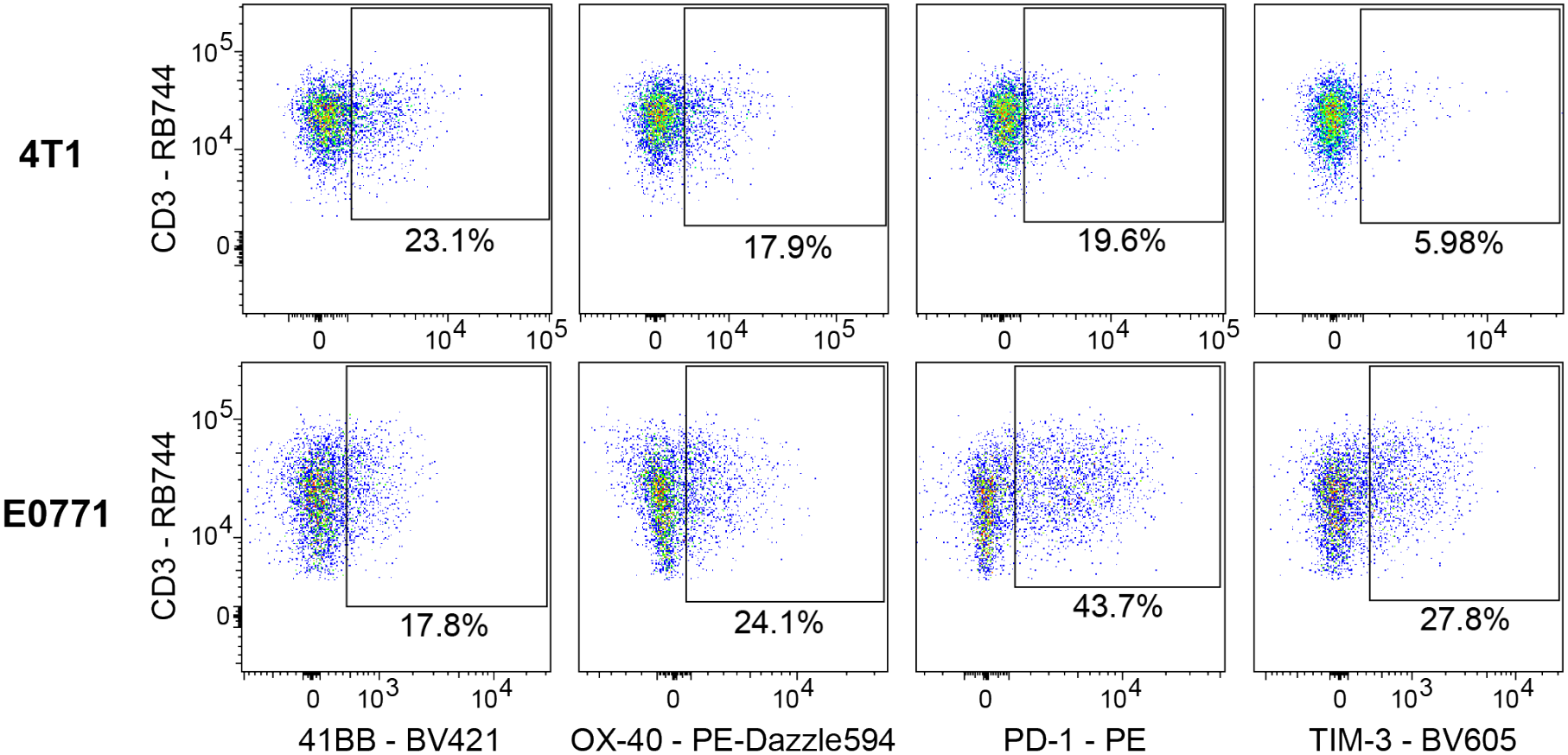
Expression of T cell activation and inhibition markers in CD4 T helper cells of **A**, 4T1 and **B**, E0771 tumors. T helper cells were identified by manual gating. The percentages indicate the amount in relation to the parent population.

**Figure 14:**
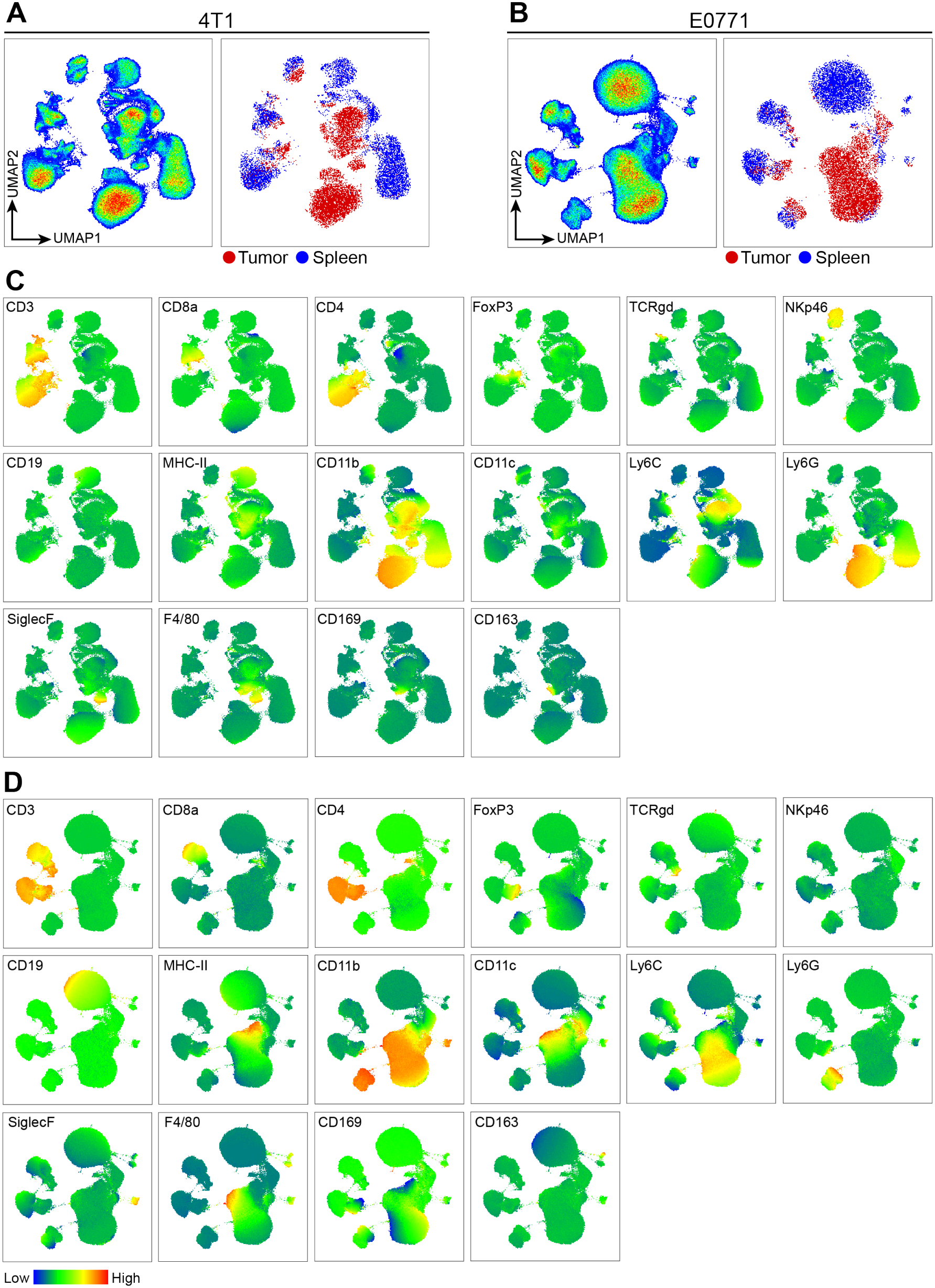
Dimensionality reduction of full-stained samples. **A** and **B**, Global UMAP and overlay of tumor and spleen samples from either 4T1 (A) or E0771 (B) bearing mice. **C** and **D,** Major lineage markers included as parameters in the UMAP are overlayed to visualize where they are expressed. The color bar indicates the level of expression, ranging from low (blue) to high (red) expression.

**Table 9:** Phenotypic definition of cellular populations.

| **Cell population** | **Phenotypic definition** | **Cell ontology term** |
|---|---|---|
| Leukocytes | (CD45<sup>+</sup>) | CL:0000738 |
| Eosinophils | (CD45<sup>+</sup>CD11b<sup>+</sup>SiglecF<sup>+</sup>) | CL:0000771 |
| Neutrophils | (CD45<sup>+</sup>CD11b<sup>+</sup>SiglecF<sup>-</sup>Ly6G<sup>+</sup>) | CL:0000775 |
| Monocytes | (CD45<sup>+</sup>CD11b<sup>+</sup>SiglecF<sup>-</sup>Ly6G<sup>-</sup>F4/80<sup>-</sup>Ly6C<sup>+</sup>) | CL:0000576 |
| iTAMs | (CD45<sup>+</sup>CD11b<sup>+</sup>SiglecF<sup>-</sup>Ly6G<sup>-</sup>F4/80<sup>+</sup>Ly6C<sup>+</sup>) |  |
| TAMs | (CD45<sup>+</sup>CD11b<sup>+</sup>SiglecF<sup>-</sup>Ly6G<sup>-</sup>F4/80<sup>+</sup>Ly6C<sup>-</sup>CD169<sup>-</sup>) |  |
| CD169+ TAMs | (CD45<sup>+</sup>CD11b<sup>+</sup>SiglecF<sup>-</sup>Ly6G<sup>-</sup>F4/80<sup>+</sup>Ly6C<sup>-</sup>CD169<sup>+</sup>) |  |
| Dendritic cells (DCs) | (CD45<sup>+</sup>CD11b<sup>+</sup>SiglecF<sup>-</sup>Ly6G<sup>-</sup>F4/80<sup>-</sup>Ly6C<sup>-</sup>CD169<sup>-</sup>) |  |
| cDC2s | (CD45<sup>+</sup>CD11b<sup>+</sup>SiglecF<sup>-</sup>Ly6G<sup>-</sup>F4/80<sup>-</sup>Ly6C<sup>-</sup>CD169<sup>-</sup>MHC-II<sup>high</sup>CD11c<sup>+</sup>SIRPα<sup>+</sup>) |  |
| cDC1s | (CD45<sup>+</sup>CD11b<sup>-</sup>CD3<sup>-</sup>CD11c<sup>+</sup>Ly6C<sup>-</sup>MHC-II<sup>high</sup>) |  |
| Resident DCs | (CD45<sup>+</sup>CD11b<sup>-</sup>CD3<sup>-</sup>CD11c<sup>+</sup>Ly6C<sup>-</sup>MHC-II<sup>high</sup>CD8a<sup>+</sup>CD103<sup>-</sup>) |  |
| Migratory DCs | (CD45<sup>+</sup>CD11b<sup>-</sup>CD3<sup>-</sup>CD11c<sup>+</sup>Ly6C<sup>-</sup>MHC-II<sup>+</sup>CD8a<sup>-</sup>CD103<sup>+</sup>) |  |
| NK/ILCs | (CD45<sup>+</sup>CD11b<sup>-</sup>NKp46<sup>+</sup>CD3<sup>-</sup>TCRγδ<sup>-</sup>CD19<sup>-</sup>Ly6C<sup>-</sup>) | CL:0000623 |
| NKp46<sup>+</sup> αβT cells | (CD45<sup>+</sup>CD11b<sup>-</sup>NKp46<sup>+</sup>CD3<sup>+</sup>) |  |
| NKp46<sup>+</sup> γδT cells | (CD45<sup>+</sup>CD11b<sup>-</sup>NKp46<sup>+</sup>CD3<sup>+</sup>TCRγδ<sup>+</sup>) |  |
| αβT cells | (CD45<sup>+</sup>CD11b<sup>-</sup>CD3<sup>+</sup>) | CL:0000084 |
| γδT cells | (CD45<sup>+</sup>CD11b<sup>-</sup>CD3<sup>+</sup>TCRγδ<sup>+</sup>) |  |
| Cytotoxic T cells | (CD45<sup>+</sup>CD11b<sup>-</sup>CD3<sup>+</sup>TCRγδ<sup>-</sup>CD8a<sup>+</sup>) | CL:0000910 |
| CD4 T cells | (CD45<sup>+</sup>CD11b<sup>-</sup>CD3<sup>+</sup>TCRγδ<sup>-</sup>CD4<sup>+</sup>) |  |
| T helper cells | (CD45<sup>+</sup>CD11b<sup>-</sup>CD3<sup>+</sup>TCRγδ<sup>-</sup>CD4<sup>+</sup>FoxP3<sup>-</sup>CD25<sup>+/-</sup>) | CL:0000912 |
| Regulatory T cells | (CD45<sup>+</sup>CD11b<sup>-</sup>CD3<sup>+</sup>TCRγδ<sup>-</sup>CD4<sup>+</sup>FoxP3<sup>+</sup>CD25<sup>+/-</sup>) | CL:0000815 |
| Naïve T cells | (CD45<sup>+</sup>CD11b<sup>-</sup>CD3<sup>+</sup>TCRγδ<sup>-</sup>CD8<sup>+</sup>CD62L<sup>+</sup>CD44<sup>low</sup>) |  |
| Central memory T cells | (CD45<sup>+</sup>CD11b<sup>-</sup>CD3<sup>+</sup>TCRγδ<sup>-</sup>CD8<sup>+</sup>CD62L<sup>+</sup>CD44<sup>+</sup>) |  |
| Effector memory T cells | (CD45<sup>+</sup>CD11b<sup>-</sup>CD3<sup>+</sup>TCRγδ<sup>-</sup>CD8a<sup>+</sup>CD62L<sup>-</sup>CD44<sup>-</sup>) |  |
| Progenitor exhausted T cells | (CD45<sup>+</sup>CD11b<sup>-</sup>CD3<sup>+</sup>TCRγδ<sup>-</sup>CD4<sup>+</sup>TCF-1<sup>+</sup>PD-1<sup>+</sup>)<br>(CD45<sup>+</sup>CD11b<sup>-</sup>CD3<sup>+</sup>TCRγδ<sup>-</sup>CD8a<sup>+</sup>TCF-1<sup>+</sup>PD-1<sup>+</sup>) |  |
| Exhausted T cells | (CD45<sup>+</sup>CD11b<sup>-</sup>CD3<sup>+</sup>TCRγδ<sup>-</sup>CD8a<sup>+</sup>TCF-1<sup>-</sup>TIM-3<sup>+</sup>LAG-3<sup>+</sup>) |  |
| B cells | (CD45<sup>+</sup>CD11b<sup>-</sup>CD3<sup>-</sup>CD11c<sup>-</sup>Ly6C<sup>-</sup>CD19<sup>+</sup>MHC-II<sup>+</sup>) | CL:0000236 |

#### 1.2.1 Lymphoid cells

It is well-established that the composition of T cell subsets and their activation status can be prognostic for the treatment response to immune checkpoint inhibitors^1,3,4^. Also other cell types, such as innate lymphoid cells (ILCs), a group of lymphoid-like cells, play a key role in the protection against cancer^5^. ILCs include cell types such as NK cells, ILC1s, ILC2s, and ILC3s. From the single cell population, lymphoid cells were identified on a plot displaying NKp46 towards CD11b based on either their expression of NKp46 or lack of CD11b expression (Figure 1A, upper left). This gating strategy was chosen to be able to identify NKp46 positive cells demonstrating a dim expression of CD11b, which has been shown to be a marker of maturation in mouse NK cells^6^. These cells would otherwise be overseen in a CD3 vs CD11b plot, another common approach to differentiate between myeloid and lymphoid immune cells. Due to the spread in the CD11b^high^ population, a polygonal gate was applied to include only CD11b^dim^ and CD11b^-^ NKp46^+^ cells, thereby minimizing the inclusion of CD11b^high^ myeloid cells.

NKp46 is expressed on NK cells, ILC1s, and a subpopulation of ILC3s. NK/ILCs were identified based on NKp46 expression and the absence of CD3, TCRγδ, Ly6C and CD19 expression^7,8^ (Figure 1A, upper and mid left). Although the panel does not include markers to further distinguish between these ILC subtypes, panels designed specifically for ILC characterization have been described elsewhere^9^. From the NKp46^+^ population, we could also identify two subset of NKp46^+^ cells expressing either CD3 or TCRγδ. (Figure 1A, mid left).

From the NKp46^-^CD11b^-^ population, T cells were identified based on their expression of the T cell co-receptor CD3ε. From this population, the major T cell subsets; γδ T cells (TCRγδ^+^), , cytotoxic T cells (CD8^+^), regulatory T cells (CD4^+^FoxP3^+^CD25^+/-^) and T helper cells (CD4^+^FoxP3^-^ CD25^+/-^) could be identified (Figure 1A, mid and lower left). First, γδ T cells were gated based on their expression of TCRγδ. From the TCRγδ^-^ population, CD8^+^ and CD4^+^ T cells could be identified. The CD4^+^ T cells could be further divided into regulatory T cells (Tregs), based on their expression of the transcription factor FoxP3 and CD25, and T helper cells (Figure 1A, lower mid). TIGIT is expressed on activated Tregs^10^ and could be detected on regulatory T cells from both 4T1, E0771 and Yummer.G tumors (Figure 1B-D) with high biological variance in the expression level. The panel also includes markers that allow to discriminate between naïve T cells (CD62L^+^CD44^low^), central memory T cells (CD62L^+^CD44^+^) and effector memory T cells (CD62L^-^CD44^+^) (Figure 1B-D)^11^. The distribution between these T-cell states varied substantially between the different tumor models (Figure 1C and 1D).

To assess different degrees of T cell activation and exhaustion, we included the following markers: PD-1, TIGIT, OX-40, LAG-3, TIM-3, 41BB and TCF-1 (Figures 1B-D and 14). Immunological exhaustion of T cells has gained increased interest in recent years, because it is believed to be one of the focal mechanisms for resistance to immunotherapy and adoptive cell therapies^12^. T cell exhaustion is defined as a hyporesponsive state, which occurs upon chronic antigen stimulation^13^. It is a gradual process described by a dynamic up- and downregulation of various markers. Cells in the early state of exhaustion, named progenitor exhausted T cells, are defined by co-expression of the transcription factor TCF-1 and the co-inhibitory molecule PD-1^14^. These cells can undergo further exhaustion, characterized by down-regulation of TCF-1 and simultaneous upregulation of additional inhibitory molecules such as TIM-3, LAG-3 and TIGIT^15,16^. Differential expression of these activation and exhaustion markers was observed across different T cells subsets and tumor types (Figure 1B-D and 14).

From the CD11b^-^ population, B cells were identified based on their co-expression of CD19 and MHC-II, and lack of CD3ε, Ly6C and CD11c expression (Figure 1A, mid, 1C and 1D). While the role of T cells has been extensively investigated in relation to cancer, the role of B cells in the TME remains unclear. Emerging evidence suggests both pro- and antitumorigenic effects of tumor-infiltrating B cells, which appears to depend on the tumor model and the specific subtype of infiltrating B cells^17^. We observed differences in both B-cell frequencies and CD19 expression levels across tumor models (Figure 1A, mid, 1C and 1D), indicating substantial biological variation in B-cell infiltration between the distinct tumor models.

#### 1.2.2 Myeloid cells

Cancer-associated myeloid cells can either promote or suppress anti-tumor immunity in the TME depending on the dominating immune subsets present^18^. In our panel, the myeloid compartment was defined based on their expression of CD11b, except for a population of conventional dendritic cells that were gated from the CD11b^-^ population as described below. Our panel includes markers to identify eosinophils and neutrophils within the CD11b^+^ myeloid subset. Eosinophils were identified by the surface expression of SiglecF and neutrophils by Ly6G expression (Figure 1A, upper mid). Both cell types are associated with inhibition, as well as promotion of tumor progression through their regulatory role on the immune system^18^. The panel does not include markers to study this in detail.

Classical monocytes are characterized as Ly6C^high^, F4/80^-^, CD11c^-^ (Figure 1A, upper right)^19^. Traditionally, monocytes are developed in the bone marrow and recruited to the tumor site upon circulation and interaction with specific chemokines and cytokines. Here, they differentiate and shape their functional phenotype upon exposure to multivariable signals defining their fate^18^. Multiple monocyte-derived myeloid subsets have been characterized in the TME. Loss of Ly6C expression and upregulation of F4/80 and CD11c expression has been described as a good discriminator between monocytes and their differencing counterparts^20^. Subsets of tumor associated macrophages (TAMs) were gated based on their expression of F4/80 and CD169 (Figure 1A, upper right). TAMs are a highly plastic and heterogeneous innate immune cell subset that drives inflammation. Factors from the TME can polarize macrophages into a variety of subpopulations depending on external stimuli from cytokine signaling. Traditionally, TAMs have been divided into two subtypes being either pro-inflammatory and anti-tumorigenic TAMs, or anti-inflammatory and pro-tumorigenic TAMs^19,21,22^. The panel allowed for identification of two major TAM subpopulations based on F4/80 and CD169 expression (Figure 1A, upper right). Surface expression of CD163 on TAMs has been correlated to tumor progression by modulating an immunosuppressive TME and infiltration of CD163^+^ TAMs are associated with poor prognosis in several human cancers^23^. From the two major TAM subpopulations we could further identify subpopulations expressing varies levels of PD-L1, CD163, CD40, and CX3CR1 (Figure 1B).

Conventional dendritic cells (cDCs) are defined as specialized antigen presenting cells (APCs), functioning as key regulators of innate and adaptive immunity. cDCs are broadly defined as cDC1s and cDC2s^18^. Using this panel, we could resolve cDC1s as CD11c^+^MHC-II^high^ from the CD11b^-^CD3^-^ population, with a subclassification of migratory and resident cDC1s expressing CD103 and CD8, respectively (Figure 1A, lower right)^24^. Tumor associated cDC1s are specialized in antigen cross-presentation and elicit cytokine production critical for priming a potent anti-tumor CD8 T-cell response in the TME^18,24^. cDC2s express CD11b^+^, CD11c^+^, MHC-II^high^ and SIRPα^+^ (Figure 1A, mid right), which classifies them as APCs important for priming and activation of CD4 T cells. This subpopulation has multiple overlapping markers with TAMs and monocytes, making them difficult to precisely define and separate^18,24^.

### 1.3 Similarity to other published OMIPs

This panel shares similarities with previously published OMIPs (Table 1). OMIP-31, OMIP-57, OMIP-76 and OMIP-79 all focus on phenotyping major T cell subsets, which include markers shared with our panel^25–28^. OMIP-32 share similarity by assessing both innate and adaptive immune cells but is divided into two separate panels and therefore requires more sample material^29^. OMIP-54 deviates by using Mass cytometry (CyTOF) for immunophenotyping leukocytes in various organs of a glioblastoma mouse model. The panel is quite comprehensive and shares overlapping adaptive and innate markers^30^. OMIP-61 focuses on defining cellular subsets of APCs, which overlap with some of the myeloid markers included in our panel^31^. Lastly, OMIP-93, OMIP-95 and OMIP-105 share similarity in its complexity and the in-depth potential of the panels, allowing characterization of both myeloid and lymphoid subsets within a single sample. Of notice, the panels in OMIP-93 and OMIP-95 have been optimized for studying lymphoid tissues, whereas the panel of OMIP-105 is developed for the complex material of tumors like our panel^32,33^.

## 2 Technical Information

### 2.1 Instrument configuration

This panel was developed using an ID7000 full spectrum flow cytometer with five spatially separated excitation lasers, positioned in the following order: 637 nm (red), 355 nm (ultraviolet), 488 nm (blue), 561 nm (yellow green) and 405 nm (violet) (SONY Biotechnology, San Jose, California). With the 5-laser configuration, the ID7000 is equipped with 147 fluorescence detectors, capable of detecting emitted light ranging from 360 nm to 845 nm. Machine performance was ensured by continuous maintenance by the FACS core facilities at Aarhus University and University of Southern Denmark. For further details on instrument configurations, see table 3 and Figure 2.

### 2.2 Materials

All materials used for the application of the panel on either murine tumor cells extracted from solid tumors or cells extracted from mice spleens, are listed in table 5.

### 2.3 Protocol

#### Animals

All mouse experiments were performed in accordance with national legislation on animal welfare and the Animal Ethics Council, license number: 2022-15-0201-01266 and 2021-15-0201-00843. Female BALB/cJrj or C57BL/6J mice at the age of 7-8 weeks were purchased from Janvier and housed under specific pathogen-free conditions in the animal facility at Department of Biomedicine, Aarhus University or at the Biomedical Laboratory, University of Southern Denmark. Animals were housed in Individually Ventilated Cage (IVC) systems (Techiplast) using either GM500 (max 4 mice) or GR900 (max 8 mice) cages with unlimited access to food and water. The health status of all animals was continuously monitored according to the FELASE guidelines by the staff at the animal facility. Light cycle was 12/12-hour, with light on from 6 am to 6 pm. The temperature was kept between 20 and 24 degrees

Celsius, and the relative humidity was kept at 55% (+/-10%). Upon arrival, all animals had a minimum of a 7-day acclimatization period before initiation of experiments.

#### Tumor Inoculation

1. Thaw 4T1 (ATCC CRL-2539, Lot 70005441), Yummer.G (friendly gifted from collaborator) or E0771 (ATCC CRL-3461, lot. 70065817) tumor cells one week before inoculation
2. Shave mice before subcutaneous inoculation of tumor cells into the right or left flank of the mice using a 1 ml syringe and G27 needle, under isoflurane anesthesia.

a. 4T1 tumors: 0.5 million cells pr inoculation, resuspended in PBS or in Corning Matrigel (5mg/mL).
b. Yummer.G tumors: 1 million cells pr inoculation in Corning Matrigel (5mg/mL).
c. E0771 tumors: 0.5 million cells pr inoculation resuspended in ECM gel.
3. Continuously follow tumor growth by measuring the tumor size using a caliper.

When the tumors reach a size of 200-400 mm^3^, euthanize mice by cervical dislocation, harvest tumors and keep in PBS on ice.

#### Tumor processing

1. Dissolve and store tumor dissociation enzymes according to manufacturer’s protocol. For each experiment, make an enzyme master mix with a reduced amount of enzyme R (10 µl/sample) to preserve antigens on immune cells (recommended by manufacturer).
2. Add 1.5 ml enzyme mix to a 60 mm petri dish. Add up to 2 tumors to the dish and cut them into smaller pieces (2-4 mm) using a razorblade.
3. Transfer all tissue to a C-tube, wash the petri dish with 1 ml enzyme mix and transfer to the C-tube (total volume of 2.5 ml).
4. Dissociate tumor tissue by attaching the C tubes to a Miltenyi Octo Dissociator using the program 37c_m_TDK2 developed for tough tumors.
5. Briefly centrifuge the tubes to collect sample at the bottom (300x*g*, 1 min).
6. Place a 70 µm cell strainer in 50 ml tubes for each sample and pre-wet with 5 ml PBS.
7. Resuspend cell pellet in 10 ml RPMI with 2 mM EDTA and pass through the cell strainer.
8. Wash the cell strainer with an additional 10 ml RPMI with 2 mM EDTA and centrifuge (300x*g*, 8 min).
9. Resuspend the cell pellet in 1 ml ACK lysis buffer and incubate for 4 min at room temperature.
10. Add 20 ml RPMI with 2 mM EDTA to each tube and centrifuge (300x*g*, 8 min).
11. Resuspend tumor samples in 2.5 ml PBS.
12. Count the cell suspension using solution 18 and a NC-250 NucleoCounter.

#### Spleen processing

1. Dissect spleen from the mice and place in a 15 ml falcon tube containing HBSS.
2. Place a 70 µm cell strainer in a 6-well plate and add 6 ml HBSS with 2 mM EDTA to cover the cell strainer.
3. Add up to 2 spleens pr. cell strainer and gently push the spleens through, using the black end of a 2.5 ml syringe.
4. Wash underneath the cell strainer with the pass-through to collect residual cells.
5. Resuspend the cells and transfer them to a 15 ml tube and centrifuge (300x*g*, 10 min).
6. Resuspend the cell pellet in 2 ml ACK lysis buffer and incubate for 4 min.
7. Add 10 ml PBS and centrifuge (300x*g*, 6 min).
8. Resuspend the cell pellet in 10 ml PBS and pass through a 70 µm cell strainer.
9. Count the cell suspension using solution 18 and a NC-250 NucleoCounter.

#### Preparation of reagents for the flow staining protocol

1. Prepare stain buffer (SB) - PBS with 5% FBS, 2 mM EDTA and 0.09% NaN3.
2. Spin down all antibodies at 10,000x*g* for 5 min to precipitate potential aggregates.
3. Thaw aliquots of Zombie near-IR and dilute 1:800 in PBS.
4. Prepare antibody dilutions and master mixes of the three staining batches according to table 4.
5. Prepare FoxP3 fixation/permeabilization buffer according to manufacturer’s protocol.
6. Prepare 1X permeabilization buffer by diluting a 10X permeabilization buffer 1:10 in ultrafiltered water.

#### Staining protocol

*General comments on the staining protocol:*

- Tandem fluorochromes with PE, PerCP or APC were all stained together with 5 µl True-Stain Monocyte Blocker pr. sample, as recommended by the manufacturer.

- All staining batches and single stains were stained together with 10 µl BD brilliant stain buffer plus.

1. Plate out 1-2 million cells pr. well in a V-bottom 96-well plate in dedicated wells for the full-stained sample, unstained samples and single stained samples. Centrifuge (400x*g*, 5 min) and discard supernatant
2. Resuspend the full-stained sample and single stained samples in 100 µl Z-NIR live/dead solution (pre-diluted 1:800). Resuspend unstained samples in 100 µl PBS. Incubate for 30 min at 4°C, protected from light.
3. Centrifuge at 400x*g*, 5 min. Discard supernatant.
4. Dilute FC block in SB to a concentration of 20 µg/ml and resuspend all samples in 50 µl block solution (blocking in 1 µg/sample). Incubate for 15 min at room temperature.
5. For full-stained samples:

a. Without removing the block, add 50 µl Extracellular (EC) staining batch 1 (table 4) and incubate 90 min at 4°C and protected from light.
b. Add 100 µl SB and centrifuge (400x*g*, 5 min). Discard supernatant.
c. Wash the plate two times in 200 µl SB
d. In fume hood, fixate the cells in 200uL FoxP3 fixation/permeabilization buffer by thorough mixing and incubate for 30 min at room temperature protected from light.
e. Centrifuge the samples (500x*g*, 5min) and discard supernatant in fume hood.
f. Wash the cells two times in 200uL 1X permeabilization buffer
g. Add Intracellular (IC) staining batch 2 (table 4) and incubate overnight at 4°C, protected from light.
6. For single stained samples (from Figure 11):

a. For antibodies in EC <u>staining batch 1</u>:

i. For each single stain sample, make a master mix of CD45 + CD11b and add 50 µl pr well, except the Z-NIR single stain sample.
ii. Dilute each antibody in staining batch 1 according to table 4 in SB, BD stain buffer plus and FC block. Add true-stain to the relevant antibodies.
iii. Add 50uL SB to the IC single stain samples.
iv. Incubate for 90 min at 4°C, protected from light.
v. Add 100 µl SB and centrifuge (400x*g*, 5 min). Discard supernatant.
vi. Wash the plate twice in 200 µl SB
vii. In fume hood, fixate the cells in 200uL FoxP3 fixation/permeabilization buffer by thorough pipetting. Incubate for 30 min at room temperature protected from light.
viii. Centrifuge the samples (500x*g*, 5min) and discard supernatant in fume hood.
ix. Wash the cells two times in 200uL 1X permeabilization buffer
x. Proceed with antibodies in IC staining batch 2
b. For antibodies in IC staining batch 2:

i. Make a master mix of CD3 and add 50 µl to the following single stain samples: PD-L1, TIM-3, TCRγδ, TIGIT, CD62L, PD-1, CD103, LAG-3, 41BB, CD8, CD4, TCF-1, CD25, OX-40, FoxP3.
ii. Dilute each antibody in staining batch 2 according to table 4 in 1X permeabilization buffer, BD stain buffer plus and FC block. Add True-Stain to the relevant antibodies.
iii. Resuspend all other single stain controls in 100 µl 1X permeabilization buffer or 50 µl if the samples have received CD3 master mix.
iv. Incubate overnight at 4°C, protected from light.
7. Following overnight incubation, wash the cells two times in 200uL 1x permeabilization buffer and resuspend all samples in 100 µl SB.
8. Store samples cold until analysis on the SONY ID7000. All samples were analyzed on the same day, within a maximum of 12 hours.

#### Staining of beads (single stain controls)

*Staining protocol for live/dead beads:*

1. Mix 1 drop Arc reactive beads with 2 µl Z-NIR (undiluted)
2. Unstained control for Arc beads: mix 1 drop of Arc reactive beads with 60 µl PBS
3. Incubate for 30 min protected from light
4. Add 100 µl PBS to each well and centrifuge (500x*g*, 5 min), discard supernatant
5. Wash in 200 µl PBS and centrifuge (500x*g*, 5 min), discard supernatant
6. Continue with step 1 under *common staining protocol for beads*

*Staining protocol for AbC Compensation beads:*

1. Add 60 µl staining buffer to each well in a 96-well V-bottom plate
2. Add 1 drop of AbC beads pr. single stain well and add 1 µl of each antibody to the designated wells and mix thoroughly by pipetting
3. Incubate the beads for 15 min, protected from light.
4. Add 100 µl SB to each well and centrifuge (500x*g*, 5 min). Discard supernatant
5. Wash in 200 µl SB and centrifuge (500x*g*, 5 min). Discard supernatant
6. For EC markers: Continue with step 1 under *common staining protocol for beads*

#### For IC markers: Continue with step 3 under *common staining protocol for beads*

*Common staining protocol for beads:*

1. In fume hood, add 200 µl FoxP3 Fixation/permeabilization buffer to each well and mix thoroughly by pipetting
2. Incubate for 30 min protected from light
3. Centrifuge the samples (500x*g*, 5 min) and discard the supernatant
4. Add 200 µl 1X permeabilization buffer to each well, centrifuge (500x*g*, 5 min), Discard supernatant
5. Repeat step 4
6. Resuspend all samples in 100 µl SB
7. Keep samples cold and protected from light until analysis within 12 hours.

## 3 Panel design and optimization

### 3.1 Strategy for fluorochrome selection and panel design

For designing the panel and selection of fluorochromes, SONYs ID7000 Panel Design Tool (available as an excel sheet from SONY Biotechnology) and FluoroFinder’s online Spectra Viewer tool were used. These tools allow for continuous evaluation of free fluorochrome spots and spectral overlap between selected markers. The markers included in the panel were selected based on their relevance in tumor immunology, ability to distinguish between the major immune cell subsets, and prognostic value in cancer and treatment outcome. Upon deciding what markers to include in the final panel, the following criteria were used to select fluorochrome conjugates:

1. Antibodies already in the inventory of the laboratory, and known to perform well, were prioritized. If such an antibody could not be used, antibodies from the same clone were prioritized.
2. Dim fluorochromes were sought to be paired with highly expressed markers.
3. Fluorochromes with high spectral overlap were assigned to markers not co-expressed on the same cell type.
4. The use of custom reagents was minimized to broaden applicability of the panel and lower the price

Based on the above-mentioned steps, 34 fluorochrome-marker combinations were determined for initial testing.

*Viability dye:*

The viability dye Fixable Zombie near-IR was chosen because it is relatively unaffected by the high degree of autofluorescence in a tumor sample.

### 3.2 Panel optimization

#### 3.2.1 Antibody titrations

All antibodies were titrated using isolated cells from 4T1 murine tumors with approximately 1 million cells per test and stained according to the general protocol described below. Each antibody was titrated in 7 dilutions ranging from 1:20 to 1:20.000, with the recommended concentration pr. test being the start dilution. To identify the titrated dilution with the highest resolution, we calculated the staining separation index (SSI) for each antibody (see equation below). A high SSI value indicates a good separation between the positive and negative population.

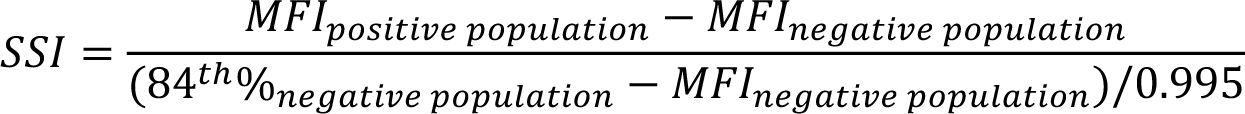

Titrations for all antibodies are illustrated in Figure 3. Table 6 displays the calculated SSI and reasoning for the selected titer. If the SSI was high across several dilutions, the lower titer was selected to minimize the spread of the negative population. All samples were stained with the live/dead discriminator Zombie near-IR and the leukocyte marker CD45, to allow evaluation of the conducted titrations on Live, CD45^+^, single cells. Selected T cell markers stated in table 6, were co-stained with CD3 to enable discrimination of these lower expressed markers within the CD3^+^ population.

CD62L and TCF-1 performed poorly when titrated on tumor cells. To enable selection of an appropriate titer for these specific markers, we conducted new titrations on isolated murine splenocytes. CD62L and TCF-1 were titrated directly on freshly isolated splenocytes from tumor-bearing mice (Figure 4 and table 7).

#### 3.2.2 Testing of alternative reagents

##### Replaced antibodies

Several antibodies were tested during panel design and optimization, but not all performed well in our experimental setup. Antibodies tested and reason for replacement are listed in Table 8. Several antibody/fluorophore combinations resulted in poor staining and insufficient resolution of the desired target population, where change of fluorochrome and/or antibody clone improved resolution and increased overall panel performance (Figure 5 A-G). Other antibody/fluorophore combinations displayed non-specific binding to undesired populations. The antibody towards NKp46 conjugated to PE-Cy5 showed binding to CD11b-high cells, which disappeared when using the same antibody clone conjugated with RB670 (Figure 5H). Similarly, the antibody towards LAG-3 conjugated with PE-Cy7 showed binding to CD3 negative cells, which disappeared when using the same antibody clone conjugated with RY775 (Figure 5I). The antibody towards CD8 conjugated with NFBlue610 showed poor resolution on CD11b negative cells and clear binding to CD11b positive cells (Figure 5J). A different antibody clone conjugated with SparkViolet538 was then tested and similarly showed poor resolution on CD3 positive cells and binding to SiglecF positive cells. This apparent unspecific binding of anti-CD8 antibodies to myeloide cells disappeared completely when using an antibody conjugated to RB613, that showed no binding to CD11b positive cells and a clear separation on CD3 positive cells (Figure 5J).

#### 3.2.3 Fluorochromes with high similarity and spillover spreading

The panel includes fluorochromes with high similarity, which is inevitable in high-parameter panels. This issue was partly overcome by assigning these fluorochromes to markers not being co-expressed. In the initial phase of panel design, similarity indices between fluorochromes were determined using FluoroFinder’s online spectra viewer tool (data not shown). However, the similarity index is based on the resemblance between the theoretical spectra of two fluorophores and does not account for either brightness of a fluorochrome or performance of the applied flow cytometer. Therefore, to assess the actual fluorescence spillover between the fluorochromes in the panel, a spillover spreading matrix (SSM) and a total spread matrix (TSM) were calculated based on the single stain beads for all 34 fluorescent markers in the panel and without the autofluorescence. The matrices were generated using FlowJO v. 10.10.0. The SSM and TSM between the selected fluorochromes can be assessed in Figure 6. The SSM was originally developed as a tool for quantifying the spillover spreading (SS) between fluorochromes across instruments^34^. Therefore, the spillover spreading values in the SSM are normalized to the intensity of the fluorochrome, measured as the median fluorescence intensity (MFI) of the positive population. This means that with an equal amount of produced spread, a bright fluorochrome will have a lower SS value than a dim fluorochrome. The TSM consists of the spillover spreading values without this normalization and thus provides a more precise prediction of the actual fluorescence spread of each fluorochrome into each other. We observed the highest total spillover spread (TSS) of RB613 into PE-Dazzle594 (TSS = 4893.69) and vice versa (TSS = 4781.09). PE-Dazzle594 is conjugated to an antibody towards OX-40 and RB613 is conjugated to an antibody toward CD8α. OX-40 is an activation marker that can be expressed on CD8^+^ T cells, and even though this co-localization could be problematic, the relatively low expression of OX-40 still allows us to separate these populations. The third highest TSS was observed for PE-Fire810 into PE, conjugated to anti-CX3CR1 and anti-PD-1, respectively. However, this spillover did not compromise population identification or introduced nonspecic signals in the FMO controls. We also observed a high TSS into eFlour660 from APC (TSS =3620.61), conjugated to anti-FoxP3 expressed in Tregs, and RB670 (TSS =3204.3), conjugated to anti-NKp46. As we do not expect co-localization between either FoxP3 and CD169 or NKp46 and CD169, respectively, we are still able to gate out the CD169^+^ macrophages and the spill over into eFlour660 can be accepted.

#### 3.2.4 Panel testing

Testing of the panel included reassessment of our staining protocol and validation of the combined panel performance:

##### 3.2.4.1 Reassessment of staining protocol

Before testing our theoretical computed panel, we reviewed the standard flow staining protocol utilized in our lab for optimal performance. Whyte et al.^35^ propose that overnight (ON) staining, combined with an intracellular (IC) staining protocol including fixation and permeabilization, can increase antibody binding abilities^35^. We therefore tested IC staining combined with ON incubation of specific markers, including lymphocyte markers for 41BB, CD25, OX-40, CD3 and NKp46, the myeloid markers for CD11c, F4/80, CD169 and SiglecF, to improve their resolution. We observed that ON staining following fixation improved the discrimination of these markers quite extensively (Figure 7A-I). Initially we also tested the extracellular markers TIGIT, TIM-3, PD-1, PD-L1, CD62L and CD44 (Fig 7J-O). The prolonged staining protocol did not improve resolution of TIM-3 or CD44 (Fig. 7K, O) and clearly decreased staining capacity of CD62L (Fig. 7N). On the other hand, resolution of PD-1, PD-L1 and TIGIT was clearly improved (Fig 7J, L-M), but we decided to keep the antibodies for 90 minutes EC staining to ensure that we detect the real extracellular expression level of these activation markers, instead of introducing a false-positive signal for potential intracellular pools of the given marker. ON staining was also performed for the intracellular markers FoxP3, Ki67 and TCF-1 (data not shown). In conclusion, overnight staining following fixation improved resolution for selected antibodies and in most cases allowed us to lower the antibody concentration, resulting in decreased risk of spill-over effects. We therefore included IC/ON staining for the markers mentioned.

##### 3.2.4.2 Panel performance

Upon choosing the final titer for all included antibodies, we wanted to test performance of the complete 34-color panel (Table 4). These experiments were conducted on 4T1 tumor tissue where all antibodies were combined in a full-stained sample and acquired an the ID7000 Spectral analyzer together with an unstained sample (see full staining protocol in section 2.3).

#### Autofluorescent extraction and Unmixing

Autofluorescence (AF) extraction and unmixing was performed using the ID7000 Acquisition and Analysis Software version 2.0.2 (SONY Biotechnologies) employing the Weighted Least Squares Method (WLSM) algorithm for spectral unmixing. An unstained sample was included in each experiment to define autofluorescence (AF) signals, which are present across various cell types and can be particularly prominent within the TME. AF signals can increase background levels and compromise resolution of fluorochromes with emission spectra overlapping the AF spectrum. To minimize this interference, AF spectra were extracted from an unstained sample and used as a spectral reference during unmixing. The AF finder tool within the ID7000 software was used to visualize and define distinct AF signals in an unstained sample. Initially, a set of gates were created around each identified AF population. When multiple AF populations were identified, spectral similarity was assessed by calculating the correlation between the spectra using the CORREL function in Microsoft Excel. AF spectra with a correlation exceeding 0.97 were considered too similar, and the population exhibiting the lowest fluorescence intensity was excluded (Figure 8A). The relevancy and contribution of each defined AF-gate were subsequently evaluated by applying different combinations of AF gates to the data. Based on these assessments, the final AF gates were selected (Figure 8B). Finally, the effectiveness of AF correction was assessed using the unmixing viewer function, enabeling visualization of the impact of AF subtraction and correction across all included fluorochromes (Figure 8C, D). For spectral unmixing of full stained 4T1, E0771, Yummer.G and spleen, a total of three, one, one and two AF gates were defined, respectively.

After defining AF gates, but prior to unmixing of the 34-color full-stain sample, positive and negative populations were assigned to single stained controls, conducted on AbC compensation beads, to define spectral references (SR) for each included fluorochrome. Based on these SR values, the SONY ID7000 software calculates an unmixing matrix utilizing the WLSM algorithm for spectral unmixing, including SR of the defined AF gates. To check precision of the computed unmixing matrix, we used the unmixing viewer and spectral reference adjuster tool in the ID7000 software, to manually inspect unmixing errors on NxN plots for all included fluorochromes. On Live single cells we manually implemented adjustments to the population discrimination (Figure 9) and used FMOs to adjust for any false double-positive populations. Some manually induced corrections can affect other fluorochromes, these are not shown here. No changes in biological patterns were observed because of the manual spillover correction.

#### Validation of the panel - Single versus full-stain resolution for each marker

After unmixing, we wanted to ensure that the resolution of all markers in a full-stained sample was maintained, compared to that in a single stained sample (Table 4, Figure 10). The tumor cells were stained and samples unmixed according to above-described protocol. All single stain samples were co-stained with the Live/dead discriminator Zombie-NiR and leukocyte marker CD45 to allow gating on Live, CD45^+^ single cells. CD11b was included to gate specifically on myeloid cells and CD3 specifically for T cell markers. In conclusion, resolution between the single stain and full stain sample was maintained and the population frequency remained comparable (Figure 10). Fluorescence Minus One (FMO) controls were included for each marker to ensure proper gating. As expected, when combining all fluorochromes in a 34-color panel, the spread of the total population increased, lowering the resolution for some markers compared to the single stain control. This can be explained by signal spillover between specific fluorochromes, as outlined in Figure 6. For CD62L-BV570, positive events was observed in the FMO sample. These positive events is caused by spillover from CD25^+^ T regulatory cells. To avoid these falls positive events, gating on CD62L was done subsequent of gating of the regulatory T cells. This completely removed the positive events in the FMO used for gating out CD62L^+^CD4/CD8 double negative T cells (Figure 11K) and CD62L^+^CD8^+^ T cells (Figure 11Q).

### Data analysis

Our multi-color panel is developed for deep immunophenotyping of the TME and can be utilized for exploratory data analysis of such. We have applied manual gating in parallel with unsupervised dimensionality reduction analysis to show panel performance. First, data was cleaned using the Peak Extraction and Cleaning Oriented Quality Control (PeacoQC Plugin V1.5.0) algorithm to omit poorly acquired events. Subsequent manual gating was performed to exclude dead cells, non-immune cells and doublets. This clean-up allowed us to evaluate specific marker expressions within live, CD45+ single cells. The manual gating of immune cell subsets is shown in Figure 1. A list of the identified immune cell populations and the phenotypic markers used to identify them, can be assessed in table 9. To ensure accurate gating, we applied fluorescence minus one (FMO) controls for markers where the positive population was difficult to distinguish from the background (Figure 11). FMO controls serve as a better negative reference than unstained samples, as they more accurately represent the spread of the negative population in a fully stained sample. We also performed manual gating on E0771 tumor samples. The differences between 4T1 and E0771 in the distribution of major immune cell populations are visualized in Figure 12 and selected phenotypic markers are shown in Figure 13 and together show that our panel can capture the high biological variance in the different immune cell populations across these models.

Besides manual gating, we visualized main immune subsets using UMAP dimensionality reduction (Figure 14). Live, CD45+ single cells from the full-stained samples of both tumor tissue and spleen from 4T1- or E0771-tumor bearing mice, respectively were down sampled to 140,000 (4T1) and 150,000 cells (E0771), respectively. UMAP for both 4T1 and E0771, respectively was constructed on a concatenated file consisting of equal numbers of tumor and spleen cells. The following lineage markers was used for generating the UMAP: CD3, CD8a, CD4, FoxP3, TCRgd, NKp46, CD19, MHC-II, CD11b, CD11c, Ly6C, Ly6G, SiglecF, F4/80, CD169, CD163, CD103, CD44, and CD62L. The global UMAP of 4T1 and E0771, respectively, with overlay of spleen and tumor cells is shown in Figure 14 A-B. Expression of individual main lineage markers is shown as a heatmap overlay to the global UMAP in Figure 14 C-D. All data analysis was conducted on unmixed samples using FlowJo Version 10.10.0, UMAP Plugin V4.1.1 with default settings; Distance metric: Euclidean; Nearest Neighbors: 15; Min Distance 0.5; # of components: 2; Weight: 0.1.

## 4 Data availability statement

FCS files from fully stained samples of tumor and spleen are publicly available at FigShare.com (https://doi.org/10.6084/m9.figshare.35270275). Data from supporting experiments, such as single stained controls, titrations, etc. will be shared upon reasonable request.

## 5 Statement of ethical issues

All animal studies were performed in accordance with national animal welfare legislation and approved under license no. 2022-15-0201-01266 and 2021-15-0201-00843. All experimental protocols regarding animal work have been approved by veterinarians from the in-house animal facility at the Department of Biomedicine, Aarhus University or Biomedical Laboratory, University of Southern Denmark. To accommodate the principles of 3R (replace, reduce, refine), optimization experiments have also been performed on tissue from excess mice from the animal facility.

## Acknowledgements

Flow cytometry was performed at the FACS Core Facility, Aarhus University, Denmark and at the Danish Center for Advanced Cell Analysis, University of Southern Denmark. The authors would like to thank the FACS Core facility at Aarhus University for their technical and methodological support, and for providing valuable feedback on the technical aspects of the manuscript. Furthermore, the authors would like to thank SONY Biotechnologies for their assistance in the initial panel design, and ongoing support on technical aspects of operating the ID7000 and performing correct unmixing in the SONY Acquisition and Analysis Software.

## Author contributions

**Lea Skovmand Jensen:** Investigation, writing, visualization, data analysis. **Klara Rasmussen Bollerup Lanng:** Investigation, writing, visualization, data analysis. **Josefine Bech Jensen:** Investigation, data analysis. **Martin Roelsgaard Jakobsen:** Conceptualization, review and editing, funding, resources. **Aida Solhøj Hansen:** Conceptualization, investigation, visualization, data analysis, review, and editing, funding, resources.

## Conflicts of Interests

All authors have no conflicts of interest to declare.

## Funding information

Funding was given by Novo Nordisk Foundation (NNF20OC0062825) and Danish Cancer Society (R231-A14090; R311-A18239) to Martin Roelsgaard Jakobsen, and by Independent Research Fund Denmark (3122-00040B) to Aida Solhøj Hansen. The 5-laser ID7000 Spectral Cell Analyzer at the FACS core facility at Aarhus University is a generous gift from the Novo Nordisk Foundation (NNF210C0066798). The Danish Center for Advanced Cell Analysis is supported by the Novo Nordisk Foundation (0075258).

## Notes

### Competing Interest Statement

The authors have declared no competing interest.

